# Dynamic vision as a low-activity combination of static image responses

**DOI:** 10.64898/2026.12.04.770444

**Authors:** Tiziano Causin, Margaret Livingstone, Moritz Wurm

**Affiliations:** Center for Mind/Brain Sciences - CIMeC, University of Trento, Rovereto 38068, Italy; Department of Neurobiology, Harvard Medical School, Boston, Massachusetts 02115, USA

## Abstract

Visual perception happens in a dynamic world, yet our knowledge about the ventral visual system is based on experiments using static images flashed out of a blank screen. How well do they generalize to dynamic vision? We presented three macaques with 100 image–movie pairs while recording multiunit activity from face-selective patches in the inferotemporal cortex. Each image was displayed either in isolation or as the final frame of a movie, matching visual input and duration across conditions. Images evoked much larger responses than movies, yet tuning preference and population geometry remained remarkably stable. Moreover, movie responses showed the same bottom-up hierarchical order seen for images, with low-level features progressively evolving into high-level features over time. Together, these findings challenge the necessity of predictive top-down mechanisms to explain dynamic visual processing. Instead, we propose a minimal model: dynamic vision can be largely understood as a low-activity combination of static image responses.

## 1 Introduction

The visual system has evolved and developed in a dynamic environment. However, the ventral stream has been almost exclusively studied with rapidly presented images flashed out of a blank screen. Dynamic vision is inherently richer than its static counterpart as it introduces temporal relationships that are otherwise absent in individual images, raising the question of which properties studied with image experiments generalize to dynamic vision. Many experiments using images have indicated that the brain works essentially as a feedforward (and recurrent) neural network in which stimulus information propagates through the visual hierarchy over time (DiCarlo & Cox, 2007; Kar et al., 2019; Kietzmann et al., 2019; Nayebi et al., 2022; Riesenhuber & Poggio, 1999); from the retina to the inferotemporal cortex (IT) and beyond, in sequential order, obtaining object representations that are progressively more invariant to lower-level visual variations (DiCarlo et al., 2012). Recently, the same low- to high-level transition of visual features has been shown to take place even within a single brain area and within a single neuron, in a fractal-like manner. Face-selective populations and individual channels in IT were observed to first encode low-level visual features and only later progress to their characteristic high-level representations (Xiao et al., 2026). Similar results have been replicated and extended to V1 and V4 (Wilson et al., 2026). Together, these findings suggest that the same bottom-up temporal hierarchy is recapitulated at multiple spatial scales. However, it remains unclear whether this hierarchical unfolding extrapolates to dynamic vision: it could potentially be an artifact of the abrupt image onset driving broad low-level responses that are later refined. In contrast, visual information in movies varies much more smoothly over time, with distinct timescales characterizing different levels of the hierarchy both in stimulus features and neural responses (Hasson et al., 2008; Piasini et al., 2021). When an object moves, its position, luminance, and orientation may change considerably, while its identity remains stable (Wiskott & Sejnowski, 2002). High-level features are more persistent, while lower-level ones are more transient. As a consequence, the greater stability of high-level features should result in greater predictability. In fact, De Vries and Wurm (2023) showed that during action observation, viewpoint-independent body posture and body motion were represented earlier than their viewpoint-dependent versions and in a predictive manner. Removing the priors on which predictions rely systematically disrupted this effect (De Vries et al., 2026). Predictive processing theories of visual perception explain this phenomenon with top-down signals. Their central tenet is that high-level predictions are signaled through feedback connections, while only prediction errors ascend bottom-up (Aizenbud et al., 2025; De Lange et al., 2018; Friston, 2010; Lee & Mumford, 2003). During dynamic vision, the hypothesis is that high-level predictions should become predominant and anticipate their lower-levels, thus inverting the bottom-up temporal hierarchy seen for images.

Moreover, the information conveyed by a movie frame depends on the temporal context in which it is presented. Many visual stimuli acquire a whole new sense in their dynamic form. For example, the meaning of most actions is best conveyed by a sequence of frames, rather than by a static snapshot. Consequently, neural tuning and representations of the same input may change based on the context in which they are presented. For example, the preference of both face- (Russ et al., 2023) and body-selective (Raman et al., 2023) neurons changes considerably depending on whether it is measured in static or dynamic settings^1^. Recent macaque electrophysiology and human EEG experiments reported a shift in selectivity towards more dynamic features at late stages of video responses (Dunnhofer, De Dieu Uwisengeyimana, & Kar, 2026; Dunnhofer, Micheloni, & Kar, 2026a, 2026b; Dunnhofer, Wehrheim, et al., 2026; Ramezanpour et al., 2024). A few studies have directly investigated the relationship between static and dynamic vision by comparing neural responses to movies and to individual frames of the same movies presented in isolation. These experiments highlighted a serious misalignment between the two conditions, both in terms of single-unit selectivity (Perrett et al., 2009; Raman et al., 2023; Russ et al., 2023), and population/multivariate representations (Dunnhofer, De Dieu Uwisengeyimana, & Kar, 2026; Montesinos et al., 2026; Raman et al., 2023; Zonneveld et al., 2026). However, in many cases, it was unclear whether these differences originated from a true change in selectivity or rather from a mismatch in input duration or processing timing. A video frame is much shorter than an image presentation and is immediately replaced by the next. At 60 fps, 12 different frames are shown in the standard 200 ms image presentation window. Moreover, movie responses can remain anchored to the past, anticipate the future, align with the present, or follow another trajectory altogether. Comparing static and dynamic responses averaged over many timebins and at a single fixed lag may therefore miss important temporal relationships.

Here, we systematically compared static and dynamic visual processing by presenting monkeys with the exact same visual input, for the same duration, either as an image or as the final frame of a short movie (Fig. 1b), while recording neural activity in face-selective patches of central and anterior IT (CIT and AIT; Fig. 1a). We found that the main difference between static and dynamic visual processing is a decrease in response magnitude. Beyond that, response geometry and bottom-up hierarchical dynamics were consistent across conditions. Without dismissing important discrepancies, these findings suggest that dynamic vision can be essentially understood as a low-activity combination of static image responses.

**Figure 1:**
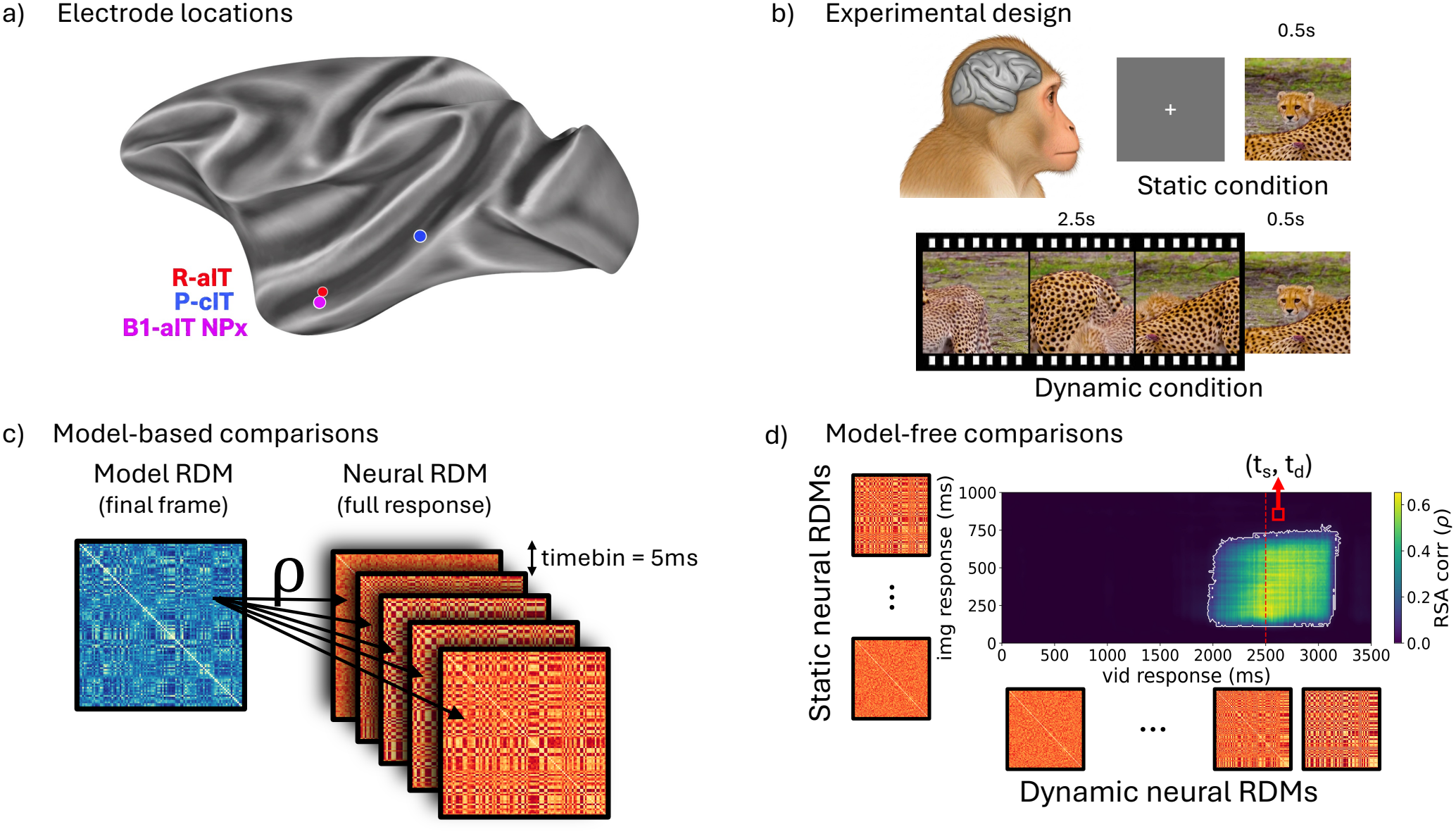
(a) Focal arrays used in this study. The anatomical location of each array was ascertained by locating the array on high-resolution cone-beam CT scans (i-CAT FLX-V, Dexis, Quakertown, PA), then the CTs were aligned to each monkey’s T1 anatomical MRI. The anatomy was warped to align to a standard NMT brain, and the CT was warped by the same parameters, so the array locations could be projected onto the NMT brain. Array P-CIT was in face patch MF; both B1-AIT-NPx and R-AIT arrays were in face patch AF, all of them in the left hemisphere. (b) Experimental design. In the dynamic condition, monkeys watched 2.5 sec long movies and then the final frame was held on the screen for another 0.5 sec (3 sec in total). In the static condition, only the final frame was presented as an image without any preceding temporal context (0.5 sec ON 0.5 sec OFF). (c) Model-based comparisons. In the static condition (see section 4.3.4.1), we compare a static model Representational Dissimilarity Matrix (RDM) of the presented images to each timebin in the neural RDM. In the dynamic condition (see section 4.3.4.2), the same procedure can be repeated for every frame of the movie. We focus on the final frame representational similarity timecourse, because it is the exact same input and model of the static condition, only the preceding temporal context changes. (d) Model-free comparisons dRSA matrix (see section 4.3.4.4). By means of dynamic Representational Similarity Analysis (dRSA), we compare each timebin’s RDM of the static response with each timebin’s RDM in the dynamic response.

## 2 Results

Three macaques were presented with 100 short movies and with the last frame of those movies in isolation, matching the visual information presented, while dramatically changing the temporal context in which it was embedded (Fig. 1b, section 4.3.2). In the dynamic condition, they watched 2.5 sec long movies, and then the final frame was held on the screen for another 0.5 sec. In the static condition, the final frame of the movies was presented as an isolated image for the same 0.5 sec, without any preceding information. To single out the unique contribution of the final frame response from the responses to previous frames of the movie, in the static condition we also presented the frames occurring 500 ms and 250 ms before the final frame (frame -500 ms and frame -250 ms, respectively). They were presented as isolated images, in random order and served as a control when studying the temporal profile of final frame representations in the dynamic condition (see section 4.3.4.5). We recorded multiunit activity from face-selective patches in CIT and AIT. Model-free and model-based analyses were then conducted to identify similarities and differences between the two experimental conditions (Fig. 1c-d).

### 2.1 Response magnitude and tuning

As an initial measure of the functional state of the visual system in the two conditions, we compared visual responses in terms of their overall activation levels.

This analysis showed that the most prominent discrepancy between static and dynamic visual processing was in the response magnitude. At the population level, the amplitude of responses to images was about 1.5-1.7 times higher than responses to videos for the same visual input (B1-AIT-NPx: Δ(static-dynamic) = 0.*1*65 *±* 0.*0*168 *µV, t*(99) = 9.*8*0, *p < 1*0^−15^, R-AIT: Δ(static-dynamic) = 5.*0*4 *±* 0.*6*04 spikes/s, *t*(99) = 8.*3*5, *p < 1*0^−12^, P-CIT: Δ(static-dynamic) = 5.*4*1 *±* 0.*6*36 spikes/s, *t*(99) = 8.*5*1, *p < 1*0^−12^, computed as indicated in the caption of Fig. 2c, but for the population average response), highlighting two very different activity states across conditions: a marked onset effect for images and a substantial habituation for videos (Fig. 2a). At the single-site level, most channels (45 out of 59) reached higher activity peaks in the static condition than in the dynamic one (Fig. 2c). All but one of the channels showing the opposite trend came from P-CIT (our least reliable array due to the number of trials).

**Figure 2:**
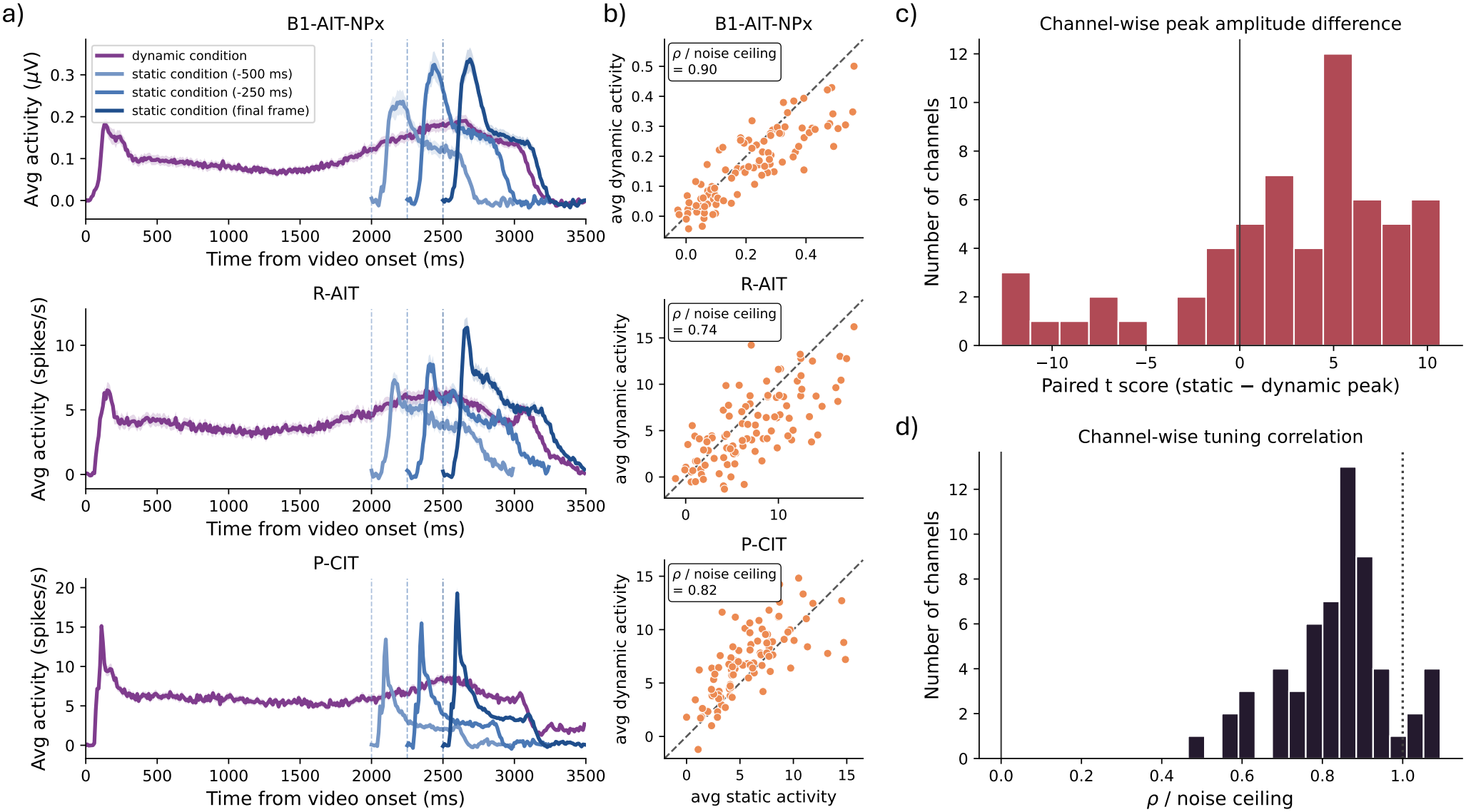
(a) Neural activity averaged over channels and stimuli in the different experimental conditions for each monkey (rows). Shading indicates standard error of the mean over stimuli. (b) Tuning rank correlation between the population average neural signal in the static and dynamic conditions for the windows 100-500ms and 2500-2900ms, respectively. The box reports Spearman’s *ρ* normalized by the population average noise ceiling. (c) Histogram showing for each channel the t-statistic (99 degrees of freedom) comparing the peak activity in the static and dynamic condition for the windows 100-500ms and 2500-2900ms, respectively. Peak amplitude was estimated for 5ms timebins smoothed with σ = 10ms. (d) Histogram showing for each channel the tuning rank correlation for the same windows as in (b) normalized by the theoretical noise ceiling of the channel.

Despite this magnitude difference, population average tuning curves maintained their preferences across viewing regimes remarkably well, showing that the change in activation did not come at the expense of a global reconfiguration (Fig. 2b). Quite the opposite: the population retained a large amount of information while reducing neural firing. This trend was also confirmed by single-site analyses, where all channels showed a significant rank correlation never below 40% of the noise ceiling (Fig. 2d; for the definition of noise ceiling see section 4.3.4.4). In particular, B1-AIT-NPx reached an average of 91.*5 ±* 1.*3*8% (mean *±* SEM) across the 30 channels.

Therefore, single-site and population-average analyses show that radically different processing states can nonetheless lead to similar tuning profiles.

### 2.2 Timecourse of geometric alignment

Tuning results raised questions about the geometrical organization of the population manifold across conditions, beyond single-site or population average activity. We therefore asked whether static and dynamic visual processing of the same stimulus elicited similar representations and what was the timecourse of that similarity. We used dynamic Representational Similarity Analysis (dRSA; De Vries and Wurm, 2023), a technique that allowed us to separately estimate the population alignment between each combination of timebins in the static and dynamic response (see section 4.3.4).

dRSA results revealed significant static-to-dynamic correlations towards the end of the video for all three monkeys, with fluctuations across monkeys related to the reliability of the array (Fig. 3a). To benchmark the similarity strength, we compared it against the split-half RDM reliability of the dynamic response (Spearman-Brown corrected). We sliced horizontally the dRSA matrix to identify which timebin (from 100 to 550ms for intervals of 50ms and stride of 10ms) in the static condition aligned best with the dynamic one and when. For the final frame, the static neural response was correlated with the dynamic one as well as was the dynamic with itself (in P-CIT it even exceeded it, because the small number of repetitions in the dynamic condition underestimates reliability). This result complements the tuning curve agreement across conditions, showing not just an average preference correlation, but rather a full-scale multidimensional similarity of the neural population.

**Figure 3:**
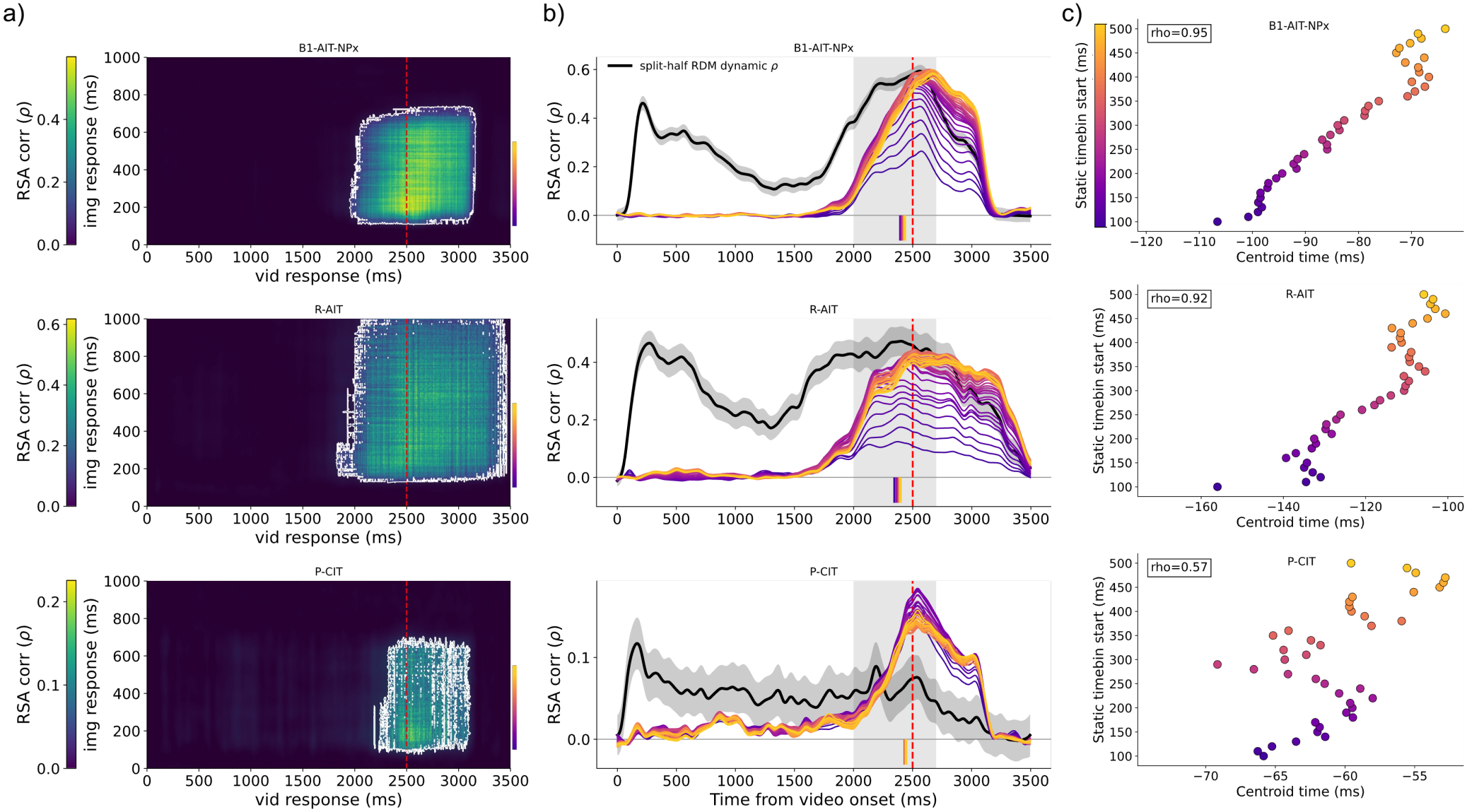
(a) Static-dynamic dRSA matrices for each monkey (rows). Each cell shows the RSA rank correlation *ρ* between the static and dynamic neural responses at a combination of static and dynamic timebins t_s_, t_d_ of 5ms (200Hz). The red vertical line indicates the final frame onset in movie time. Contour lines indicate clusters of significant mass (p < 0.001). (b) Static-dynamic representational similarity timecourses (RSt) for different horizontal slices of the dRSA matrices in (a) (50 ms slices from 100 to 550 ms with 10 ms stride, each slice corresponds to 10 timebins of 5 ms each, the color code of each slice is also shown on the right side of dRSA matrices in (a)). They are compared to the split-half RDM reliability of the dynamic signal (black); error bars are the standard deviation over 20 different splits. Vertical sticks indicate the centroid for each of the slices (visualization inspired by Wilson et al., 2026). Gray shading indicates the [2000, 2700]ms range over which centroids were computed. For plotting purposes, lines are smoothed with σ = 30ms. P-CIT low split-half reliability is due to the fewer number of repetitions, making it the least reliable array. (c) Temporal score scatterplots of the static slices (50 ms slices from 100 to 550 ms of the static response, with 10ms stride, colours as in (b)) for each monkey (rows), indicated by their start on the y-axis: centroids of each timebin’s static-dynamic similarity timecourse in [2000, 2700]ms, relative to the final frame onset. Centroids are computed on the unsmoothed timecourses. Boxes report Spearman’s ρ between timebin order and latency. P-values are not reported because dots derive from overlapping timebins and so they are not independent. The order remains the same when choosing non-overlapping timebins (stride 50ms). Peaks (after smoothing with σ = 30ms; scatterplots not shown) give B1-AIT-NPx: ρ = 0.75; R-AIT: ρ = 0.69; P-CIT: ρ = *−*0.22.

Nonetheless, the theoretical noise ceiling (section 4.3.4.4) was higher than the split-half reliability (Fig. 4b, red dotted line), suggesting that a geometrical gap between conditions still persisted despite the strong alignment. Moreover, no single slice was able to capture the entire unfolding of the dynamic response around the last frame. Instead, successive slices of the static response captured the sequence of timebins in the dynamic condition (Fig. 3b). In B1-AIT-NPx and R-AIT, this resulted in a strong correlation between the temporal evolution in the static and dynamic responses, both in terms of centroids and peaks (Fig. 3c, see section 4.3.4.3).

**Figure 4:**
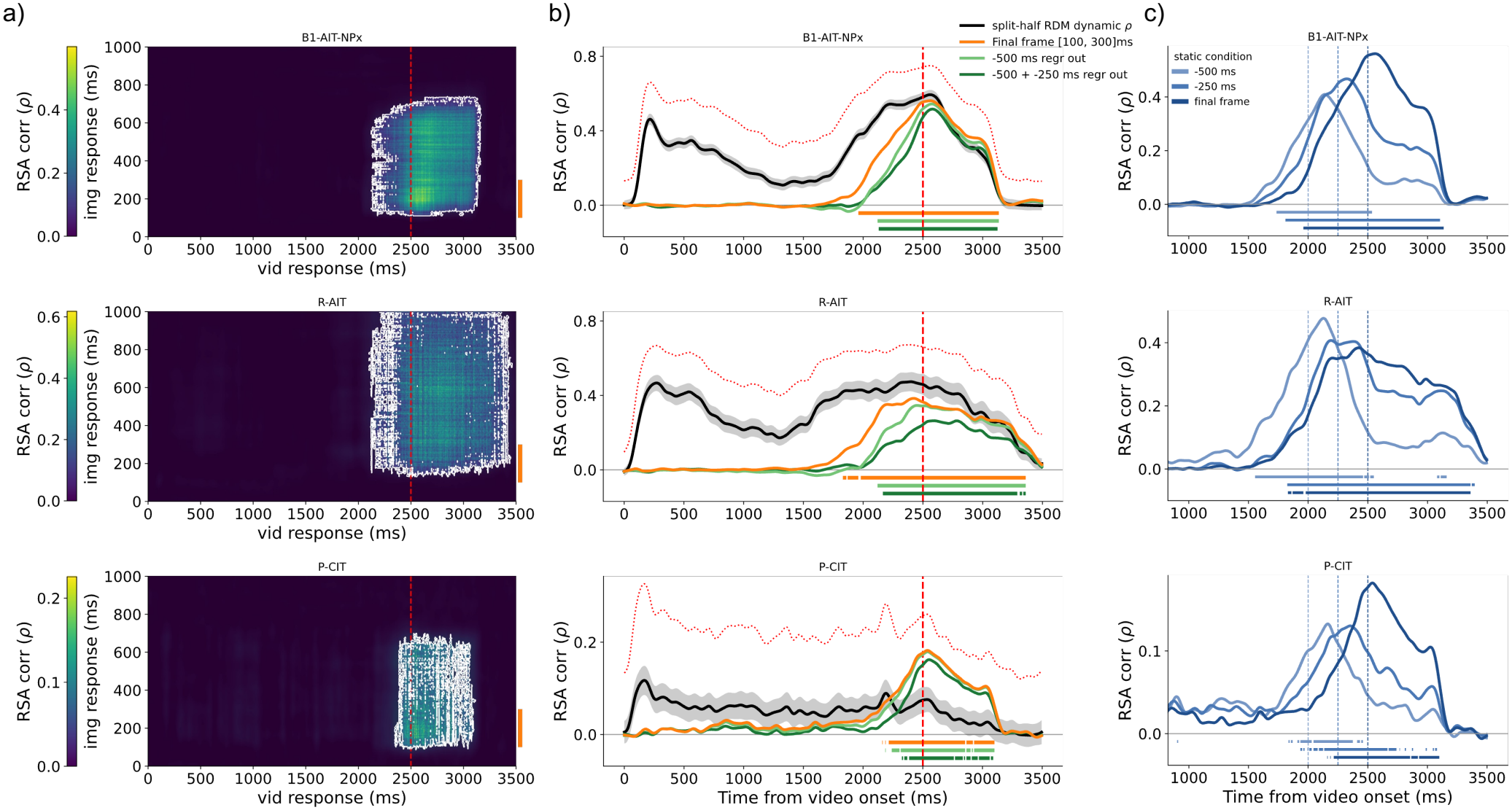
(a) Static-dynamic dRSA matrices for each monkey after regressing out responses to frames -500 and -250ms from the final frame (see section 4.3.4.5). White contour lines indicate significant correlations that survived cluster-mass correction (p < 0.001). (b) Static-dynamic RSt for the horizontal slice [100, 300]ms of the static response, before (orange) and after regressing out the RDM computed from the -500 ms frame (light green) or from both the -500 and -250 ms frames (dark green). The red dotted line is the noise ceiling. Horizontal bars indicate significant correlations that survived cluster-mass correction (p < 0.001). (c) Static-dynamic similarity timecourses for each monkey computed with the static responses to the frames at -500 ms, -250 ms and to the final frame. Each curve is the similarity timecourse between the [100, 300]ms averaged window of the corresponding static condition frame and the entire dynamic response (here we start from 1000ms). Vertical dashed lines indicate the onset of each frame in movie time. Horizontal bars below indicate clusters of significant mass (p < 0.001). For plotting purposes, curves are smoothed with σ = 30ms.

Then, we examined how the onset of this alignment was influenced by previous stimulus history. Interestingly, the correlation begins around 500ms before the final frame occurrence, suggesting an alignment that precedes the onset of the stimulus that is represented, i.e. predictive processing. Two interpretations can explain this anticipatory similarity. IT may actively anticipate its response to the final frame before it actually appears on the screen, resulting in a prediction of the future reflected in the neural geometry. Alternatively, the same timecourse could arise from the fact that IT is reactively processing temporally redundant visual stimuli, therefore producing temporally redundant neural responses. Due to their visual similarity, adjacent frames elicit similar neural responses. As a consequence, the response to preceding frames could influence the estimated similarity timecourse by mixing the unique content of the final frame with what has already been shown in the rest of the movie.

To adjudicate between these hypotheses, we also recorded the static neural responses to frames occurring 250ms and 500ms before the final frame. We then regressed them out from the final frame and recomputed the same analysis with the residuals (see section 4.3.4.5). After this control, the anticipatory similarity was largely suppressed, leaving almost exclusively correlations that started approximately at 2250ms (Fig. 4a,b), i.e. after the presentation time of our regressor. We always left at least 250ms between the regressor and the target to leave some margin in the residuals. Nonetheless, as the regressor approached the last frame (from -500ms to -250ms), the anticipatory similarity was also pushed towards the last frame. Although we cannot exclude a prediction happening less than 250ms before the final frame, this simple regression control serves as a demonstration that what is anticipated about the final frame largely reflects the information that was already present before its onset.

### 2.3 The same bottom-up hierarchy of visual features is present in the static and dynamic conditions

To better understand the temporal evolution of the neural signal across levels of visual features, we used evenly spaced layers of 8 different ANNs: AlexNet (Krizhevsky et al., 2012), ZFNet (Zeiler & Fergus, 2013), ResNet-50 (He et al., 2015), ConvNeXt-V2-H (Woo et al., 2023), I-JEPA-H (Assran et al., 2023), SigLIP2 (Tschannen et al., 2025), DINOv2-g (Oquab et al., 2023), DINOv3-H (Siméoni et al., 2025). Activations were mapped into the top 1000 principal components (PCs, after sparse random projection to ℝ^10,000^; Li et al., 2006) of ecoset (Mehrer et al., 2021), a larger dataset that allowed us to obtain interpretable hierarchical visual features that are consistent across models. We present AlexNet’s results in the main figures because it is the simplest, most interpretable and widely used model. The other 7 models (different architectures, training datasets, training objectives) show the same trend, with some variations at the level of individual monkeys (Supplementary Fig. 5 and Supplementary Tables 1 to 7).

Several studies in the field of artificial intelligence interpretability have highlighted the fact that low-level visual features are encoded in shallow layers, while high-level ones in deep layers, and that this transition occurs gradually through the ANN architecture (Dorszewski et al., 2025; Ghiasi et al., 2022; Olah et al., 2017; Zeiler & Fergus, 2013). To qualitatively test this result, we visualize the principal components of our ANNs in ecoset validation and test sets (56.5k images). Different ANNs showed similar results. Early-layer PCs encode low-level visual dimensions like colors, spatial frequency, and cardinal orientations; middle layers encode various color combinations of objects and backgrounds, shapes, and the animacy/inanimacy distinction; deep layers encode categorical information and more abstract visual features (for a visualization of the extreme images of the first five PCs in each of AlexNet’s 7 layers see Supplementary Fig. 7). However, the properties of a computational model are always conditional on the dataset in which they are observed and this procedure does not guarantee that the same transition will occur in our smaller dataset. Therefore, we then calculated six summary image statistics on the 100 final frames used in this experiment (see section 4.3.3). Four of them about low-level image statistics (CIELAB pixels, CIELAB mean and standard deviation, spatial-frequency spectrum, and GIST) and the other two about classification accuracy and abstract (language) understanding of the scene. We then applied RSA to correlate these image statistics (excluding image classification) to the layers used in the experiment (each layer in each model separately). Low-level descriptors correlated best with shallow layers and then decreased in deep ones, while high-level descriptors followed the opposite trend, increasing in their correlation and classification accuracy with depth (Supplementary Fig. 8).

Having confirmed that hierarchical ANNs faithfully represent the low-to-high level visual features transition in our dataset, the unit of analysis then becomes the similarity timecourse for each of these layer models and the neural population, thought to capture the evolution of visual representations at different processing stages (Wilson et al., 2026; Xiao et al., 2026).

We first reproduced previous analyses for static images (Wilson et al., 2026; Xiao et al., 2026), and then applied the same method to investigate specific frames in the dynamic condition.

In the static condition, all three monkeys showed the characteristic low- to high-level progression in the first 250ms of the response (Fig. 5a-c, left column, Table 1, for individual timecourses and scatterplots, see Supplementary Figs. 2 to 4). This replication verifies that a serial bottom-up hierarchy (driven by onset, response accumulation, and recurrence; see section 4.3.4.3) is indeed taking place during static visual processing in IT, also for the stimulus set and arrays used in this study.

**Figure 5:**
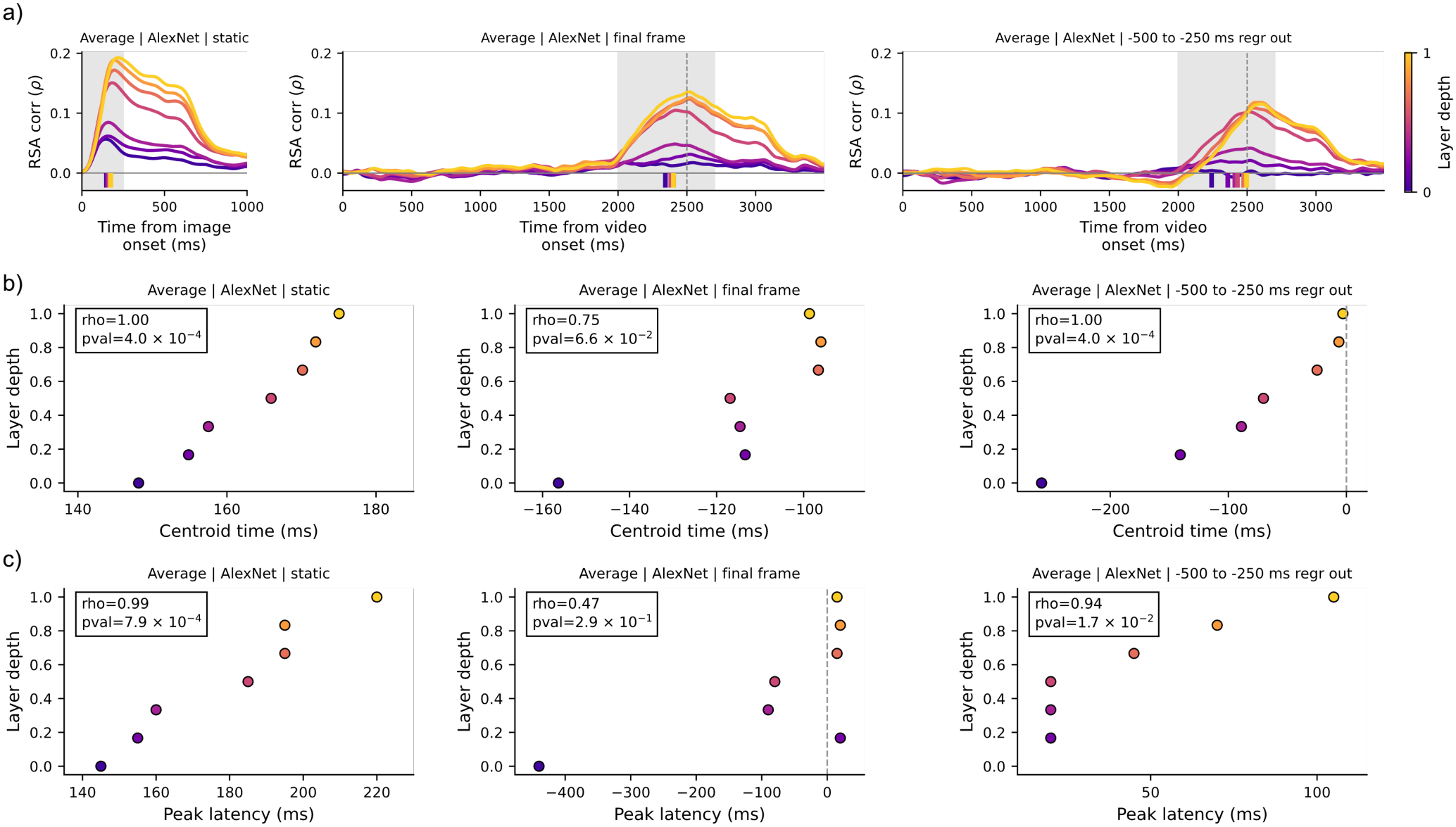
AlexNet results on the timecourses averaged across the three monkeys. (a) Layer-wise similarity timecourses; columns display: static condition, final frame slice, final frame slice after regressing out the model features of the frames from -500 to -250 ms. For visualization purposes, after averaging, curves are smoothed with σ = 30ms. Vertical sticks indicate the centroid of the unsmoothed averaged timecourse computed in the shaded range [0, 250]ms for the static condition and [2000, 2700]ms for the dynamic condition (a large range to capture the whole shape of every RSt). (b-c) Temporal score scatterplots computed on the monkey-averaged timecourses: (b) centroids and (c) peaks; columns as in (a).

**Table 1:**
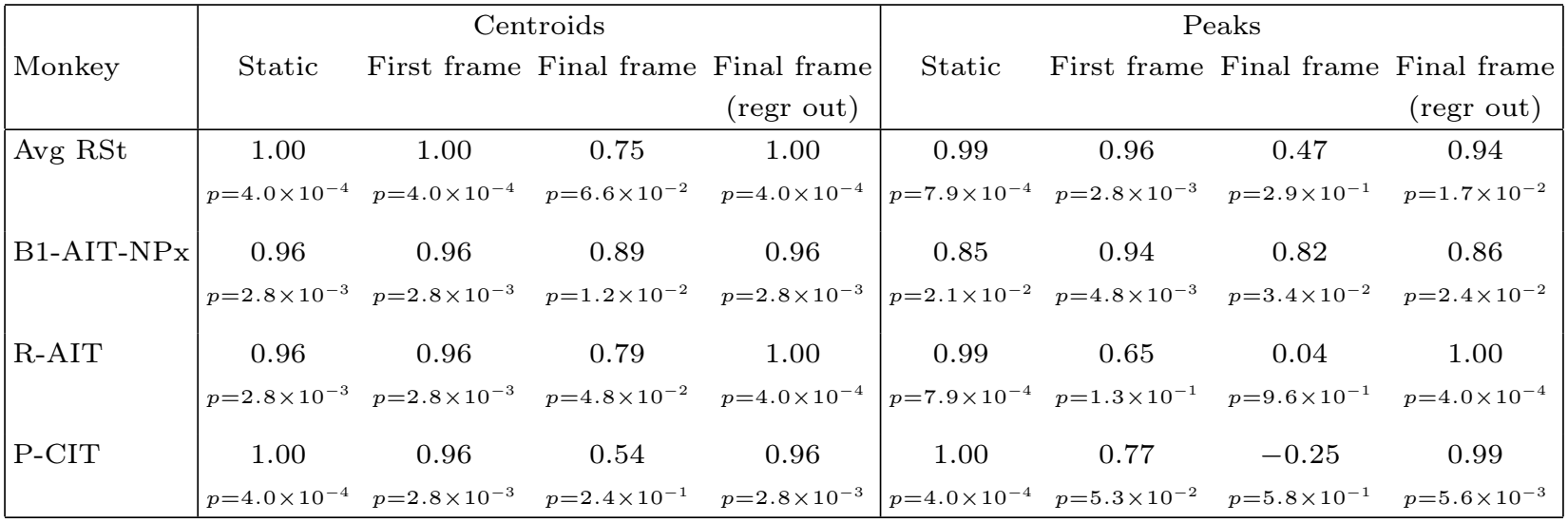
AlexNet temporal scores (7 layers) for each monkey and for the monkey-averaged timecourses (Avg RSt): Spearman ρ between layer depth and centroid time (Centroids) or peak latency (Peaks) across layers, with its p value below. Final frame (regr out): final frame slice after regressing out the model features of the frames from -500 to -250 ms.

|  | Centroids |  |  |  | Peaks |  |  |  |
| Monkey | Static | First frame | Final frame | Final frame (regr out) | Static | First frame | Final frame | Final frame (regr out) |
|---|---|---|---|---|---|---|---|---|
| Avg RSt | 1.00<br>*p*=4.0×10<sup>−4</sup> | 1.00<br>*p*=4.0×10<sup>−4</sup> | 0.75<br>*p*=6.6×10<sup>−2</sup> | 1.00<br>*p*=4.0×10<sup>−4</sup> | 0.99<br>*p*=7.9×10<sup>−4</sup> | 0.96<br>*p*=2.8×10<sup>−3</sup> | 0.47<br>*p*=2.9×10<sup>−1</sup> | 0.94<br>*p*=1.7×10<sup>−2</sup> |
| B1-AIT-NPx | 0.96<br>*p*=2.8×10<sup>−3</sup> | 0.96<br>*p*=2.8×10<sup>−3</sup> | 0.89<br>*p*=1.2×10<sup>−2</sup> | 0.96<br>*p*=2.8×10<sup>−3</sup> | 0.85<br>*p*=2.1×10<sup>−2</sup> | 0.94<br>*p*=4.8×10<sup>−3</sup> | 0.82<br>*p*=3.4×10<sup>−2</sup> | 0.86<br>*p*=2.4×10<sup>−2</sup> |
| R-AIT | 0.96<br>*p*=2.8×10<sup>−3</sup> | 0.96<br>*p*=2.8×10<sup>−3</sup> | 0.79<br>*p*=4.8×10<sup>−2</sup> | 1.00<br>*p*=4.0×10<sup>−4</sup> | 0.99<br>*p*=7.9×10<sup>−4</sup> | 0.65<br>*p*=1.3×10<sup>−1</sup> | 0.04<br>*p*=9.6×10<sup>−1</sup> | 1.00<br>*p*=4.0×10<sup>−4</sup> |
| P-CIT | 1.00<br>*p*=4.0×10<sup>−4</sup> | 0.96<br>*p*=2.8×10<sup>−3</sup> | 0.54<br>*p*=2.4×10<sup>−1</sup> | 0.96<br>*p*=2.8×10<sup>−3</sup> | 1.00<br>*p*=4.0×10<sup>−4</sup> | 0.77<br>*p*=5.3×10<sup>−2</sup> | −0.25<br>*p*=5.8×10<sup>−1</sup> | 0.99<br>*p*=5.6×10<sup>−3</sup> |

To understand the role of temporal context in these dynamics, we then asked whether the same effect happened for specific movie frames. We started by taking the first frame slice of the dRSA matrix in every ANN layer to estimate its latency. The resulting temporal score scatterplot (i.e. the association between layer depth and peak/centroid time; see section 4.3.4.3 and Raugel et al., 2025) is similar to what was observed in the static condition, suggesting that the continuously changing stream of information in the movie did not alter these dynamics (Table 1, Supplementary Fig. 1). However, the onset of the first frame corresponds to the movie onset, and so similar conditions to the static analysis hold.

We therefore applied the same algorithm to the final frame, which by design had the same input and model features of the static condition, but was now preceded by a rich, smoothly varying temporal context of 2.5 sec. For the final frame, timecourses were shifted to earlier timepoints with respect to the static condition, and centroid/peak temporal scores were weakened or ceased following their original sequential order for some models, especially at the individual level (Fig. 5b-c, Table 1, Supplementary Tables 1 to 7).

As for the model-free comparison, we reasoned that such anticipatory similarity and disruption of bottom-up hierarchical dynamics might be due to model/signal autocorrelation, rather than active prediction. To test this hypothesis, we performed a similar regression analysis, this time on ANN layer features. After regressing out model RDMs at model time -500 ms to -250 ms from the final frame, we recomputed the similarity timecourse with model residuals that could not be linearly predicted from previous frames (see section 4.3.4.5). As in model-free comparisons, this control considerably reduced the anticipatory similarity. Moreover, it markedly increased peak and centroid temporal scores (see Table 1, Supplementary Tables 1 to 7), showing that the model autocorrelation played an important role in hiding this pattern. Regressing out the preceding frames increased temporal scores in all eight networks for centroids (median Δ*ρ =* 0.*2*6; two-sided Wilcoxon signed-rank test, *W* ^*−*^ *=* 0, *n =* 8, *p =* 0.*0*08) and in seven out of eight for peaks (median Δ*ρ =* 0.*3*1; *W* ^*−*^ *=* 1, *n =* 8, *p =* 0.*0*16). Notably, positive temporal scores are not spontaneously generated by ANNs’ autocorrelation profiles. Differences in autocorrelation width across layers do not lead to any significant correlation in centroid time after the regression control (Supplementary Fig. 6 and Supplementary Table 8; the two models with an almost significant temporal score are ResNet-50 and SigLIP2, but they are nonetheless much lower with respect to the one obtained with neural responses: 0.48 vs 0.92 for ResNet-50 and 0.37 vs 0.85 for SigLIP2).

Overall, these results demonstrate that, during movie watching, IT retains a component of the same serial processing observed for static images, along with slower modes that are shared across movie frames and are not necessarily sequential.

### 2.4 Neural dynamics reflect different processing regimes

Along with geometry, a complementary way to compare static with dynamic visual processing is through their latent dynamics (Cunningham & Yu, 2014; Ostrow et al., 2023).

The stimulus-averaged trajectories projected onto the first two principal components of the static response provide another perspective on the magnitude difference between conditions (see section 4.3.5, Fig. 6a; similar results hold for PCA with dynamic responses, Supplementary Fig. 9a). The typical static curve starts from a random orientation with a very small norm, traces a large loop, and finally goes back to the low-activity state of the beginning. The dynamic path converges onto the same low-activity state, but starts at an already advanced point in the trajectory because of the previous 2.5 sec.

**Figure 6:**
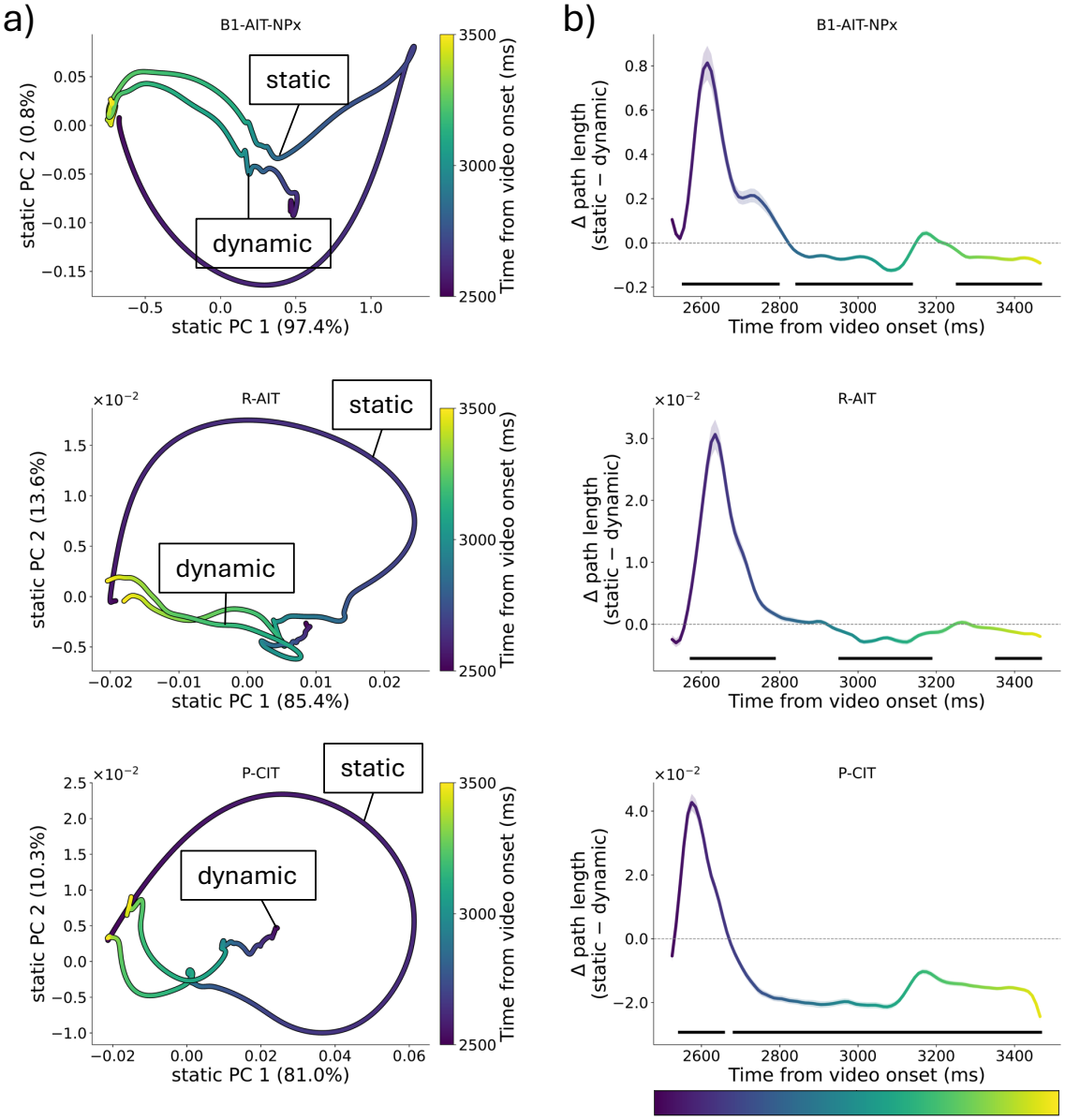
(a) Stimulus-averaged population trajectories projected onto the first two principal components of the static response for each monkey (rows): static condition (image response) and dynamic condition (movie response from the final frame onset to 1000 ms later). Colour indicates time from video onset, with the image onset aligned to the final frame onset (2500 ms). For visualization purposes, trajectories are smoothed with σ = 20ms and then upsampled to 2000Hz with cubic spline interpolation. (b) Path length difference (static *−* dynamic) in sliding 50 ms windows (10ms steps) over the 1000 ms of final frame/image presentation. The shaded area is the SEM across stimuli. Horizontal bars indicate clusters of significant mass (p < 0.001).

If we consider the 1000ms of final frame/image presentation (same input, 500ms ON 500ms OFF), the static trajectory covers a much larger path length (Fig. 6b), showing a greater speed in its first stages. This is not just a trivial magnitude difference, as similar results hold when we normalize to unit length (Supplementary Fig. 9b), meaning that the angle of the population vector is changing more rapidly when an image is flashed on a blank screen.

## 3 Discussion

Here, we asked how a continuous temporal context modulates visual responses at a high stage of the ventral hierarchy. We recorded multi-unit activity from monkey IT in static and dynamic settings, while keeping the target visual input and its duration identical across conditions. Although movies evoked drastically lower responses than images, they preserved the underlying representational geometry. Moreover, model-free and model-based analyses highlighted the same bottom-up hierarchical order for images and videos, with low-level features progressively evolving into high-level features over time. Although dynamic responses aligned with the representation of the final frame *≈*500 ms before its onset, regression controls revealed that this anticipation was driven by the visual content already present in earlier frames.

### 3.1 Response tuning and geometry are consistent across viewing conditions

Images elicited larger responses than the final frame of movies, highlighting the role of adaptation in dynamic perception, where some modes of the stimuli are stable over time. This also underscores the prominent contribution of image onset in amplifying the response amplitude recorded during image experiments.

Beyond response amplitude, tuning curves and neural population geometry were surprisingly robust across experimental conditions. Despite evident habituation, movie responses reproduced static image representations, though at substantially lower activation levels. What we found is different from what has previously been reported in the literature, especially for IT face-selective neurons (Russ et al., 2023). This experiment demonstrates the importance of matching the input in all its low-level properties - including duration - when comparing movies to images. Together with the use of multivariate methods and fine-grained temporal investigation, these small refinements enhanced the detection of previously unexplored latent factors and temporal relationships, shedding new light on how IT works in dynamic settings. Importantly, no single static timebin could fully capture the entire dynamic signal timecourse around the final frame, showing that both for static and dynamic stimuli, averaging neural responses over a large window might miss specific associations and weaken the estimated similarity.

The high representational alignment between static and dynamic vision suggests that IT population exhibits highly similar responses to the same input, regardless of what it is preceded by. Yet, this similarity was most prominent in the second-order isomorphism captured by RSA (Kriegeskorte et al., 2008; Shepard & Chipman, 1970) with a distance measure that privileged angular relationships (cosine distance). Due to differences in the reliability of the two conditions, the theoretical noise ceiling - which is higher than the split-half reliability of the dynamic signal - was not fully reached. As a result, dynamic representations may still carry additional response subspaces (Dunnhofer, Micheloni, & Kar, 2026b) that are less reproducible between trials or less temporally precise.

### 3.2 Dynamic visual responses reflect bottom-up processing and lazy anticipation rather than active prediction

Along with geometry, we also investigated the latency and order with which representations of the final frame appeared in the dynamic condition. Model-based (Fig. 5b,c) and model-free (Fig. 3c) comparisons provide convergent evidence that dynamic visual responses unfold with the same bottom-up order of static images, challenging the popular view that dynamic visual processing in IT is predominantly shaped by top-down predictions rather than stimulus-driven information. We compared each timebin of the two signals cross-temporally with dRSA, discovering that, in correspondence of the final frame, the dynamic condition followed the same temporal evolution of the static condition (Fig. 3b,c). In B1-AIT-NPx and R-AIT, successive slices of the static response corresponded to successive timebins of the dynamic response, resulting in a strong coupling between the progression of static slices and the moment in the dynamic response they captured best. Model-based analyses with hierarchical ANNs confirmed that a transition from low- to high-level visual features underlies this temporal association. After accounting for stimulus history, the last frame showed the same feature-level progression of the static condition. Our results provide the first piece of evidence that dynamic vision unfolds with the same bottom-up hierarchy that has been reported in static vision (Wilson et al., 2026; Xiao et al., 2026) and during continuous speech perception (Goldstein et al., 2025; Raugel et al., 2025).

Moreover, the static-to-dynamic model-free correspondence anticipated the onset of the final frame by *≈*500 ms. Subsequent regression analyses revealed this anticipatory similarity to be driven by the shared visual content between previous frames and the final one, thereby constraining the type of anticipation carried out by IT during dynamic visual processing. This implies that what is anticipated about the final frame was already presented before (a similar argument is put forward by Schönmann et al., 2025 for language). We term this phenomenon lazy anticipation, as opposed to active prediction. While active predictions target the unique content of the final frame, lazy anticipation automatically exploits what is shared between the past and the current frame, without any additional inference. For example, in Fig. 1b, lazy anticipation can forecast only the spotted mantle of the cheetah, while active prediction would also predict the unforeseen cub face. Lazy anticipation is the bottom-up emergent property of a system controlled (Huang et al., 2025) by widely autocorrelated visual stimulation (Hasson et al., 2008; Piasini et al., 2021). In addition to regression controls, we investigated this mechanism by correlating image responses to the final frame, frame -500 ms, and frame -250 ms (all of them presented in isolation, i.e. static condition) with the dynamic condition response. As the corresponding frame gets closer in the movie, the similarity rises, peaks around the target frame time, and then declines (Fig. 4c). Since only a tiny subset of pixels changes in the step between one frame and the next (Dong & Atick, 1995), responses to frames that are close in time are also similar to each other, even when they are not presented in sequence. The overlap between different frame curves suggests the presence of a shared response component across frames that can anticipate and facilitate the processing of the final frame, similar to priming.

Trajectory analyses independently confirmed that the temporal context of the movie provides the neural population with a “hot start” for processing the final frame. In the dynamic condition, the final frame adds little new information: the neural population is already largely aligned with the content of the final frame thanks to the preceding stimulus history that offered a context. In contrast, image onset in the static condition occurs when the neural population is in a low-activity state and randomly oriented (during the inter-stimulus interval). Unlike the dynamic condition, now the final frame constitutes the only information available and the visual change with respect to the blank screen is both large and abrupt, similar to a square wave. As a consequence, although movie responses are initially slower (Fig. 6b and Supplementary Fig. 9b), they anticipate image responses because their starting point is already close to the representation of the final frame. Still, the different initial positions at which the two conditions received the final frame did not alter their bottom-up order of processing, especially after accounting for the past stimulus history.

### 3.3 Limitations of the study and future directions

In this study we focused only on face-selective patches in IT. We do not know whether non-face-selective neurons and other brain areas behave similarly. Moreover, since we recorded only from a tiny fraction of neurons, we do not know whether other subpopulations of face-selective neurons in IT may show different characteristics. Also, our conclusions are restricted to the stimulus set that we have used (100 image-video pairs; see section 4.3.2).

In classical predictive coding (Friston, 2003), the argument about the inversion of the bottom-up transition should apply across brain areas. IT, like other brain areas, should feed back to regions that are lower in the hierarchy. Here, we loosely use it to address bottom-up processing within the same brain area. The same expectation about inversion of the hierarchy should still be valid, but future studies may investigate the same questions at a whole-network scale, as has already been done in speech perception (Goldstein et al., 2025; Raugel et al., 2025).

dRSA (De Vries & Wurm, 2023) considers every timebin separately, focusing on cross-temporal geometrical aspects of the neural signal while largely overlooking other dynamical system properties, like state-space trajectory and the underlying vector field (Ostrow et al., 2023). As we have briefly shown, big differences emerge when studying neural responses as dynamical systems (Fig. 6, Supplementary Fig. 9). Although our analyses are still very qualitative, we see this avenue as a promising complementary perspective for future studies.

Finally, although our stimuli were movies, macaques were still passively fixating on the screen. It is possible that during free-viewing, unconstrained behavior, or with a task, predictive processing can become more explicit in neural responses. For the present experimental setup, lazy anticipation is a more parsimonious account of the evidence we observe.

### 3.4 Conclusions

In conclusion, during dynamic visual processing, static image tuning and geometry were preserved even in the face of a substantial decrease in activation, suggesting that adaptation massively reshapes neural activity without changing the pairwise angular relationships between population representations. While not excluding the emergence of more dynamic features alongside image-like representations, we report a strong geometrical similarity across viewing conditions. However, the correlation was not confined to a fixed pair of static and dynamic timebins; instead it unfolded over time following the same low- to high-level visual transition, with successive stages of the dynamic response corresponding to successive stages of the static response and to progressively more abstract visual features. Determining a single latency for features that are temporally distributed may be inherently ambiguous, therefore, when we accounted for information that is shared across multiple frames, the usual bottom-up order of feature processing was significantly enhanced. The similarity between past stimulus history and the final frame could also explain the anticipatory similarity observed in model-free analyses. We conclude that IT develops visual representations that are largely invariant to temporal context in terms of tuning rank, geometry, timecourse, and hierarchical dynamics. Our minimal conceptual model thus describes dynamic visual processing as a low-activity combination of static image responses.

## Acknowledgments

We would like to warmly thank Federica Bencivenga and Saloni Sharma for their useful feedback on the manuscript. This work was supported by the National Institutes of Health grants P30 EY012196, R01 EY025670, and R01 NS123778 to M.L. and Fondo Italiano per la Scienza (FIS00003032) to M.W.

## Author contributions

Conceptualization: T.C., M.L., and M.W.; methodology: T.C.; software: T.C.; investigation: M.L.; resources: M.L.; visualization: T.C.; funding acquisition: M.L. and M.W.; supervision: M.L. and M.W.; writing – original draft: T.C.; writing – review and editing: T.C., M.L., and M.W.

## Declaration of generative AI and AI-assisted technologies in the manuscript preparation process

During the preparation of this work, the authors used Claude Code (Anthropic) and Codex (OpenAI) to code and debug the analyses and edit the manuscript. After using these tools, the authors reviewed and edited the content as needed and take full responsibility for the content of the published article.

## 4 Methods

### 4.1 Resource availability

#### Lead contact

Requests for further information and resources should be directed to and will be fulfilled by the lead contact, Tiziano Causin.

#### Materials availability

The 100 image–movie pairs used as stimuli in this study will be deposited and made publicly available as of the date of publication.

#### Data and code availability

- Neural data reported in this paper will be shared upon request.
- All analysis code will be made publicly available on GitHub upon publication.

### 4.2 Experimental model and study participant details

Two male Rhesus macaques and one male pigtailed macaque (*Macaca mulatta* and *Macaca nemestrina*, 11-14 kg, all adult) were used in this study. All procedures were approved by the Institutional Animal Care and Use Committee and conformed to NIH guidelines provided in the Guide for the Care and Use of Laboratory Animals.

### 4.3 Method details

#### 4.3.1 Data acquisition

The monkeys were implanted with custom-made titanium headposts and chronic microelectrode arrays (Fig. 1a). The monkeys were rewarded with juice for maintaining fixation on a spot in the middle of an LCD monitor 57 cm in front of the monkey. Trials were aborted if monkeys watched outside the fixation window (1 degree from the fixation cross). Gaze position was monitored using an ISCAN infrared eye tracking system (ISCAN, Woburn, MA). MonkeyLogic (https://monkeylogic.nimh.nih.gov/) was used as the experimental control software.

Animals were chronically implanted with a floating microelectrode array (FMA, 64 channels, MicroProbes, Gaithersburg, MD), a microwire array (MWA, 64 channels; MicroProbes), or long (45mm) Neuropixels array (IMEC, Leuven, Belgium). The arrays were implanted chronically; the craniotomy was sealed with surgical silicone and then sealed to the skull with dental cement. One array was an FMA implanted in the posterior face patch in IT (P-CIT); individual recording sites were separated by 400 microns, and the maximum distance between sites was 3.5mm. One array was MWA, which are bundles of fine (12*µm* diameter) wires that splay out and float in the cortex (R-AIT). The wire tips remained within 1–2mm from each other as assessed by high resolution cone-beam CT (i-CAT FLX-V, Dexis, Quakertown, PA; see also McMahon et al., 2014). The data for monkey B1-AIT-NPx were collected from the tipmost 7.7 mm of a 45mm Neuropixels probe, in order to have a homogeneous IT population. Neural signals from FMA and MWA were amplified and sampled at 40 kHz using OmniPlex data acquisition systems (Plexon, Dallas, TX). Multi-unit spiking activity was detected online using a threshold-crossing criterion at 3.5 standard deviations. Neuropixels data were acquired at 30 kHz (action-potential band) using SpikeGLX software (Janelia Research) and preprocessed using CatGT, which includes global-average referencing. We quantified Neuropixels activity by the multi-unit activity envelope (MUAe). The MUAe was calculated with custom code that, following previously described methods (Chen et al., 2020; Supèr & Roelfsema, 2005), performed bandpass filtering (forward-backward Butterworth filter, effectively 6th order, 300–3000 Hz), rectification (taking the absolute value), lowpass filtering (at 200 Hz), and finally down-sampling to 1 kHz. The resulting MUAe provides an instantaneous measure of aggregate spiking activity near the electrode (Brosch et al., 1995; Legatt et al., 1980) and does not depend on an arbitrary spike-detection threshold. For all arrays, neural signals were synchronized by TTL events to task data. Synchronized image-onset event times were defined using photodiode signals.

The chronically implanted arrays provided stable recording for weeks, even months, allowing us to present a hundred images/videos with many repetitions over recording sessions. We assessed recording stability for the datasets used in this study by the consistency of image selectivity. For each monkey, we only included sites having an average Pearson’s split-half reliability of at least 0.4 (not corrected) over 50 splits for the final frame static condition images in the window 60-200ms. This procedure retained 30 channels in B1-AIT-NPx, 8 channels in R-AIT, and 21 channels in P-CIT.

#### 4.3.2 Experimental design

The experiment comprised two conditions: static and dynamic visual presentation. In the dynamic condition, monkeys watched 3 sec movies, followed by an OFF period of 0.5 sec. For the first 2.5 sec, the movie proceeded as a sequence of frames at 60 fps, and the final frame was held on the screen for the remaining 0.5 sec. In the static condition, the last frame of dynamic condition movies was displayed in isolation for 0.5 sec ON and 0.5 sec OFF, without any preceding stimulus history. This manipulation therefore presented the exact same visual input for the same duration, but embedded in two distinct temporal contexts: a rich, continuous stimulus history in the dynamic condition, and an abrupt onset with no stimulus history in the static one. In addition, to control for response autocorrelation (see section 4.3.4.5), we presented two additional types of static images (always in isolation), corresponding to movie frames occurring 250ms and 500ms before the final frame.

The stimulus set contained 100 custom-made image-movie pairs. Videos featured rich visual transitions and temporal variations. They were selected and cropped such that the main subject appeared at the center of the screen only in the final frames of the movie, to limit the correlation between the last frame and previous ones. Videos included animate objects such as human and monkey faces, bodies and hands, as well as other animals like cats or dogs.

#### 4.3.3 Computational modeling

Artificial Neural Networks (ANNs) for image processing have proven to be powerful tools for many different computer vision and neuroscientific applications (Assran et al., 2023; Güçlü & Van Gerven, 2015; Krizhevsky et al., 2012; Siméoni et al., 2025; Yamins et al., 2014).

In the present study, we do not use them as digital twins of the ventral visual system, but rather as powerful hierarchical feature extractors capable of capturing different, nested aspects of the visual world. In their shallow layers, they encode low-level image statistics (Ingrosso & Goldt, 2022; Krizhevsky et al., 2012), while through a series of gradual, non-linear transformations deep layers encode high-level visual features (Dorszewski et al., 2025; Ghiasi et al., 2022; Olah et al., 2017; Zeiler & Fergus, 2013) that can be easily fine-tuned for various downstream tasks such as image classification, object detection, image segmentation, depth estimation.

We used 8 different ANNs: AlexNet (Krizhevsky et al., 2012), ZFNet (Zeiler & Fergus, 2013), ResNet-50 (He et al., 2015), ConvNeXt-V2-H (Woo et al., 2023), I-JEPA-H (Assran et al., 2023), SigLIP2 (Tschannen et al., 2025), DINOv2-g (Oquab et al., 2023), DINOv3-H (Siméoni et al., 2025). They span the last 15 years of machine vision research, differing in architecture, number of parameters, depth, training dataset, and training objective. In the main results we show AlexNet for the simplicity and interpretability of its features and effects.

We capitalize on the hierarchical organization of the ANNs by extracting their activations at evenly spaced layers, to capture the transition of visual features described above. To improve the consistency across models and our understanding of the features we are using, we map every layer’s activations onto the first 1000 principal components computed on a larger and richer dataset than ours: ecoset validation and test set (56.5k images; Mehrer et al., 2021; we first use sparse random projection to reduce the dimensionality to 10,000; Li et al., 2006).

We extract ANN activations from each frame in our movies. This yields a feature vector 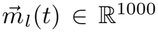, where 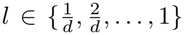 denotes relative layer depth (*d b*eing the total depth of the ANN) and *t t*he timestamp of the corresponding video frame. Each layer is treated as an *independent* model of the neural signal, allowing us to test the unfolding of neural representations across ordered levels of visual information.

To qualitatively characterize the main axes of variation in our models, we then visualize the highest and lowest valued images for the first five components of each layer of AlexNet (Supplementary Fig. 7; similar PCs appear for other ANNs). Subsequently, we quantitatively verify that shallow layers encode low-level and deep layers high-level image properties in our dataset. We related the activations of every layer to six well-known low- and high-level properties computed for the 100 final movie frames. For five of them we then compute a representational dissimilarity matrix (RDM; see section 4.3.4.1) which we correlate with the RDM of each ANN layer (Supplementary Fig. 8). For the sixth property (decoding accuracy) it was not necessary to use representational similarity analysis.

Images were resized to 224 *×* 224 pixels and converted to the CIELAB color space. As low-level properties, we used four descriptors: (i) the *CIELAB pixels*, i.e. the values *I(x, y)* = [*L*^*∗*^(*x, y), a*^*∗*^(*x, y), b*^*∗*^(*x, y)*] of every pixel of the image downsampled to 32 *×* 32 (3072 dimensions); (ii) the *CIELAB mean and standard deviation*, i.e. the non-spatial vector 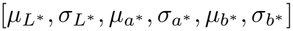 computed over all pixels; (iii) the *spatial-frequency spectrum* of the lightness channel *L*^*∗*^, i.e. the log-amplitude of the 2D Fourier transform of the Hann-windowed image, averaged within 16 log-spaced radial bands from 1 to 112 cycles/image; (iv) the *GIST* descriptor (Oliva & Torralba, 2001) of *L*^*∗*^, i.e. the logarithm of the energy of a bank of quadrature-pair Gabor filters (4 wavelengths, from 4 to 32 pixels, *×* 8 orientations, about one octave of bandwidth) averaged within each cell of a 4 *×* 4 grid (512 dimensions), which retains the coarse spatial layout of orientations and scales. Each descriptor dimension was z-scored across images and the RDM was computed with the same distance measure used for the model RDMs.

As high-level properties, we used (i) *image captions*: a vision-language model (Qwen2.5-VL-3B-Instruct; Bai et al., 2025) described each image in one or two sentences (prompt: “Describe this image in one or two sentences: the main subjects, what they are doing, and the setting.”), and each output caption was then processed with a text embedding model (Qwen3-Embedding-0.6B, last-layer hidden state of the final token, 1024 dimensions; Zhang et al., 2025); the caption RDM was computed from these embeddings; (ii) *object categories*: each image was labeled by zero-shot classification with SigLIP 2 (so400m/14, Tschannen et al., 2025) among 16 “a photo of {category}” prompts, and we kept the categories with at least five images (six categories, 92 images: monkeys or apes, 47; cats, 10; wild animals, 10; people, 10; human faces, 8; dogs, 7). For each layer, we trained a multinomial logistic regression (class-balanced, L2 penalty selected by inner 3-fold cross-validation, features z-scored within each training fold, including the inner folds used to select the penalty) to predict the category from the PC-projected activations, and report the balanced accuracy over five repetitions of stratified five-fold cross-validation (chance level = 1*/6*).

#### 4.3.4 dynamic Representational Similarity Analysis

Dynamic Representational Similarity Analysis (dRSA) has been used to investigate the temporal evolution of stimulus-response correspondence at the representational level (Birk et al., 2025; De Vries & Wurm, 2023; De Vries et al., 2026; Sartzetaki et al., 2025; Xiao et al., 2026). Here, we adapt it to directly compare the responses recorded during the two experimental conditions, in a model-free manner. Subsequently, we use it to estimate the latency and strength of correlation between neural responses and computational models for both images and videos.

For clarity and consistency with previous literature, in the methods below we first introduce the model-based version and then extend it to address the static-dynamic direct comparison, following the opposite order in which results are reported.

##### 4.3.4.1 Static condition

In the static condition, a static image presentation elicits time-varying neural responses (divided into 5ms timebins). By extracting the activations of layer *l i*n an image encoder (see section 4.3.3), we can obtain a vectorized representation of the *i*^*th*^ *i*mage in the stimulus set 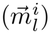. A model Representational Dissimilarity Matrix (RDM_*l*_) encoding pairwise distances between images is computed such that 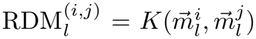 where *K i*s a dissimilarity measure. We set 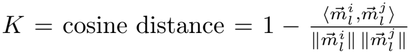 after mean-pattern centering (Op De Beeck, 2010). Likewise, we can compute a time-varying neural RDM such that 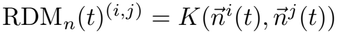, where 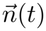 is the neural population vector recorded at timebin *t i*n the response to the static image. We then correlate RDM_*l*_ *w*ith RDM_*n*_*(t)* at each timebin and obtain a representational similarity timecourse (RSt), showing the Spearman’s rank correlation coefficient *ρ b*etween the RDM_*l*_ *a*nd RDM_*n*_*(t)* as a function of *t (*Fig. 1c). We separately compute one RSt curve for each layer *l i*n the target ANN.

##### 4.3.4.2 Dynamic condition

On the neural side, the type of signal remains essentially the same: we still record neural population responses that vary over time - only, they are longer because of the longer stimulus presentation. The visual input, however, is also time-varying now. At its core, a video is a sequence of briefly presented static frames, and each can be considered as a separate image. We thus extend the approach used in the static condition by computing one separate RSt for each frame (Fig. 1c). By vertically stacking different frames’ RSts together, we obtain a dRSA matrix (dRSA_mat), that describes the stimulus-response geometrical associations in a full cross-temporal way. Practically speaking, dRSA matrix compares each frame in the movie to each timebin in the neural signal.

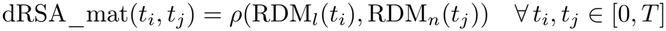

where *t*_*i*_, *t*_*j*_ *a*re two arbitrary points in time and *T i*s the movie and neural response length (3.5 sec in total, including the inter-stimulus interval). Its horizontal slices (dRSA_mat(*t*_*i*_ *= c, t*_*j*_ *=* [0, *T ]*)) are analogous to the output timecourse of the static condition, as they show the RSt over the dynamic response duration while keeping the visual input constant. We analyze two important frame slices: the first and the final frame. The former to understand qualitative similarities between image and movie onset, the latter to investigate how the final frame is perceived based on the temporal context in which it is embedded.

##### 4.3.4.3 Peak and centroid estimation

The analysis of image and frame slices in the static and dynamic conditions leaves us with one RSt for each layer in the ANN. To better interpret the subtle differences that occur between different layer models, we need to compress them into one summary statistic.

The most immediate one is the peak, the moment at which the neural-model alignment is the strongest. However, since each timepoint combination is computed independently from the others, peaks are not always fully reliable as an isolated noisy spike may influence the whole estimation. Therefore, before peak estimation, we smooth the RSts with a Gaussian kernel of *σ =* 30ms. In so doing, we exchange temporal resolution for more robust estimates across layers in relative terms.

A more stable way of compressing RSts into one value is to use the center of mass (centroid) of the curve. Given a time range [*t*_*b*_, *t*_*e*_] (time beginning and time end), the centroid *c i*s a weighted sum over timebin identity computed as

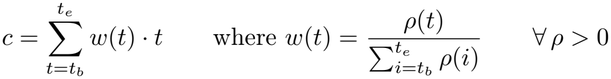

so *w(t)* is just neural-model *ρ*, normalized to have unit sum within the selected time range.

For the static condition and first frame slice, we estimate peaks and centroids within [0, 250]ms. For the last frame, the range is [2000, 2700]ms, a large window to comfortably capture both anticipatory and reactive effects. Centroid and peak have different meanings. If we considered RSts to be probability distributions, the peak would correspond to the mode, while the centroid to the mean. Also, they differ in their neural interpretation, as the peak is thought to more strongly capture onset-related effects, while the centroid is also influenced by recurrent representations that are sustained over longer periods of time. After having computed peak/centroid time for each layer, we plot them against their position in the network (layer depth) to obtain a temporal score scatterplot (Raugel et al., 2025). To exclude curves with poor correspondence to neural data, we only consider layers reaching at least *ρ =* 0.*0*1. We assessed the statistical significance of temporal scores by permuting layer indices. We used exact permutation tests for networks with 7 or 16 layers and 10 million random permutations for deeper networks. Since RSts and temporal scores are measured through RSA, we interpret them as a mixture of three factors. 1) Response onset: the shortest time possible the neural signal takes from the retina to the target brain area. 2) Response accumulation: the mean latency at which the neurons of a brain area become active. Unlike response onset, it reflects the whole population’s timing on average, since some neurons may respond early while others lag behind (Schmolesky et al., 1998). 3) Recurrent processing: given the timescale that different layer centroids/peaks span, it is likely that recurrent connections play a role in the hierarchical dynamics we measure, both in the static and dynamic conditions.

##### 4.3.4.4 Model-free comparisons

In its general form, dRSA_mat(*A, B)* is an operator that calculates the exhaustive set of time-by-time comparisons of two time series, not necessarily belonging to the same temporal reference frame. We use it to directly measure the strength and latency of alignment between the neural activity elicited across the two experimental conditions. Conceptually, we are asking how well the image response correlates with the video response and when.

The resulting dRSA matrix is a *T*_*s*_ *× T*_*d*_ *m*atrix, where *T*_*s*_ *a*nd *T*_*d*_ *a*re the number of timebins in the static and dynamic conditions respectively (Fig. 1d). Rows of this matrix use a single timebin in the static condition as a model for the dynamic response to estimate the moment at which the target image representation arises in the dynamic response.

The reference point of this cross-temporal comparison is the onset of the last frame in the movie (at 2500ms), when the visual input of the two conditions becomes identical. Should a significant static-dynamic similarity arise before the onset of the final frame, this would mean that dynamic neural representations anticipate their putative response to the last frame before it occurs, a hallmark of predictive processing in dRSA (but see section 4.3.4.5).

To identify statistically significant clusters in the dRSA matrix, we perform a two-step permutation analysis (for RSA entries and cluster-mass correction). In order to assess whether the entry *i, j i*s a candidate member for a cluster, we compute the null distribution by shuffling stimulus labels on the static response side 10,000 times before computing the RDM. We then compare the *ρ(i, j)* obtained without shuffling against that distribution. A cell could be included in a cluster if it exceeded the point-wise null threshold, i.e. if *ρ(i, j)* was larger than 99.9% of the values in the null distribution (p < 0.001). In order to correct for multiple comparisons (one for each of the 200 *×* 700 entries at 200Hz), we then use a cluster-mass permutation test. Adjacent entries exceeding the cluster-forming threshold defined above are grouped into clusters (connected by edges, not diagonals). The mass of each cluster is defined as the sum of its *ρ v*alues. Clusters with fewer than 80 cells are not shown. We apply the same thresholding and clustering to each of the 10,000 null matrices obtained by shuffling the stimulus labels, and record the largest cluster mass of each. If a cluster in the original non-shuffled matrix has a mass larger than 99.9% of these maximal null cluster masses (p < 0.001), it is considered significant.

To better visualize how specific stages of the static response correlate with the dynamic response, we then divided the static condition into 50ms timebins, from 100ms to 550ms, with 10ms stride (Fig. 3b). Each timebin roughly corresponds to the average of 10 horizontal slices in the dRSA matrix, except that averaging is done on the raw neural signal, before computing RSA. We then estimate their peaks and centroids and plot them as was done for ANN layers (Fig. 3c).

We then keep just one broader timebin [100, 300]ms in the static response to visualize the static-dynamic association for the average static timebin and to understand how the RSt changes when accounting for the visual responses that have already occurred (see section 4.3.4.5). For computing significance of the curves in Fig. 4b-c, we use the 1D analogue of the cluster procedure described above.

Given that the two signals are noisy, we also compute the largest observable static-to-dynamic correlation. If they were perfectly correlated, the theoretical noise ceiling would be 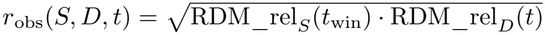, where RDM_rel_*S*_ *a*nd RDM_rel_*D*_ *a*re the Spearman-Brown corrected split-half RDM reliabilities of the static (*t*_*w*in_ = [100, *3*00]ms) and dynamic signals, respectively. This calculation is exact only for specific assumptions that are not met in our analyses (e.g. additive and independent noise, linear correlation). For this reason, we provide the dynamic split-half RDM reliability as a more direct and intuitive comparison. The same formula applies for computing the noise ceilings of population-average and individual channels (Fig. 2b,d), where split-half reliability is computed for tuning curves in fixed windows [100, *5*00]ms and [2500, *2*900]ms instead of RDMs.

##### 4.3.4.5 Regressing out the past

An intrinsic property of dynamic visual stimuli is that they are temporally redundant. Once analyses become time-resolved both on the model and response side, temporal dependencies arise that can hinder our understanding of the true process underlying measurements and statistical calculations (Schönmann et al., 2025).

As an example, consider the final frame slice. Two alternative explanations may account for a significant neural-model alignment that arises before the last frame. On the one hand, the brain might be actively predicting the new visual information about to be presented. On the other hand, previous frames are visually similar to the last one and, as a result, the observed anticipatory similarity may reflect content already presented instead of the new, unique information yet to be presented. As a control, we remove the information already displayed in previous frames from the final one. We use a simple ordinary least-squares (OLS) regression that predicts the target model RDM at time *t w*ith a linear combination of model RDMs at previous timepoints [2000, …, *2*250]ms (16 frames at 60fps).

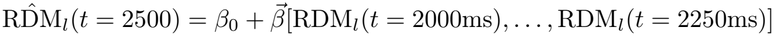

and then recompute RSts with the residuals 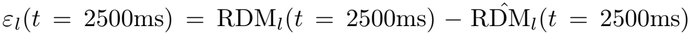. In total, we use 16 regressors to predict 4950 samples (the number of RDM entries, with at most 100 independent directions).

Similarly, in model-free analyses we single out the unique contribution of the final frame response in the static condition from the response recorded to previous frames presented in isolation (-500ms and -250ms). To achieve this, we again use OLS.

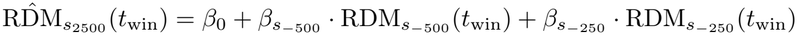

where *t*_*w*in_ is the timebin [100, *3*00]ms in the static condition.

For the full static-dynamic dRSA matrices (Fig. 4a), this model is quite rigid, as it assumes an exact correspondence in the temporal evolution of the responses to the three frames. To mitigate that, we apply the same regression at every static timebin *t a*nd include temporal lags of the regressors (delay embedding), to account for small differences in response latency across the three frames. For each *t*, the regressors are the RDMs of the -500 and -250ms frames at all timebins within *±*50ms of *t (*21 lags of Δ = 5ms each, 42 regressors in total; at the edges of the static response, the first or last timebin is repeated):

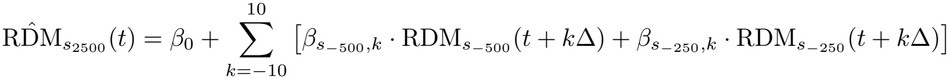

The residuals then replace 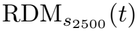, and we recompute the dRSA with them.

#### 4.3.5 Neural trajectory and path length calculation

Single-channel and dRSA analyses focused on specific aspects of visual responses. However, amplitude and geometry are not the only characteristics of a neural code, especially because the two experimental conditions differ most prominently in their dynamics.

In order to visualize the population dynamics elicited by movies and images, we separately compute the first two principal components of the stimulus-averaged static and dynamic condition signals (*W*_*s*_, *W*_*d*_ *∈* ℝ^*d×2*^ respectively, where *d i*s the number of sites in the target monkey). For the latter, we excluded the first 150ms to remove response onset that is already present in the static condition. Subsequently, we map each timebin of both conditions’ population vectors onto a common basis (either *W*_*s*_ *o*r *W*_*d*_) to visualize their trajectory in a low-dimensional space (Cunningham & Yu, 2014). For the dynamic condition, we show just the last 1000ms, to include only the final frame presentation and the subsequent OFF period: the exact same visual input presented in the static condition. On average, the static condition covered a much wider trajectory with respect to the dynamic one in the same amount of time. To capture potential speed differences and their temporal evolution, we computed path length over a sliding window of size 50ms and stride 10ms.

We smoothed timecourses with *σ =* 20ms to reduce noisy jitter. We then define the path length *L a*t time *t a*s the sum of Euclidean distances (in the full neural space, not only the first two components) between consecutive timebins within the selected window:

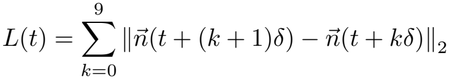

where *δ =* 5ms, and *t d*enotes the window start.

We then aligned both conditions to the onset of the final frame and compared them as Δ(*t)* = *L*_*s*_*(t) − L*_*d*_*(t)*. We used a two-sided Wilcoxon signed rank test across paired stimuli (p *< 0*.*0*01) corrected with the same cluster-mass permutation above (p *< 0*.*0*01; see section 4.3.4.4).

## 5 Supplementary figures and tables

**Supplementary Figure 1:**
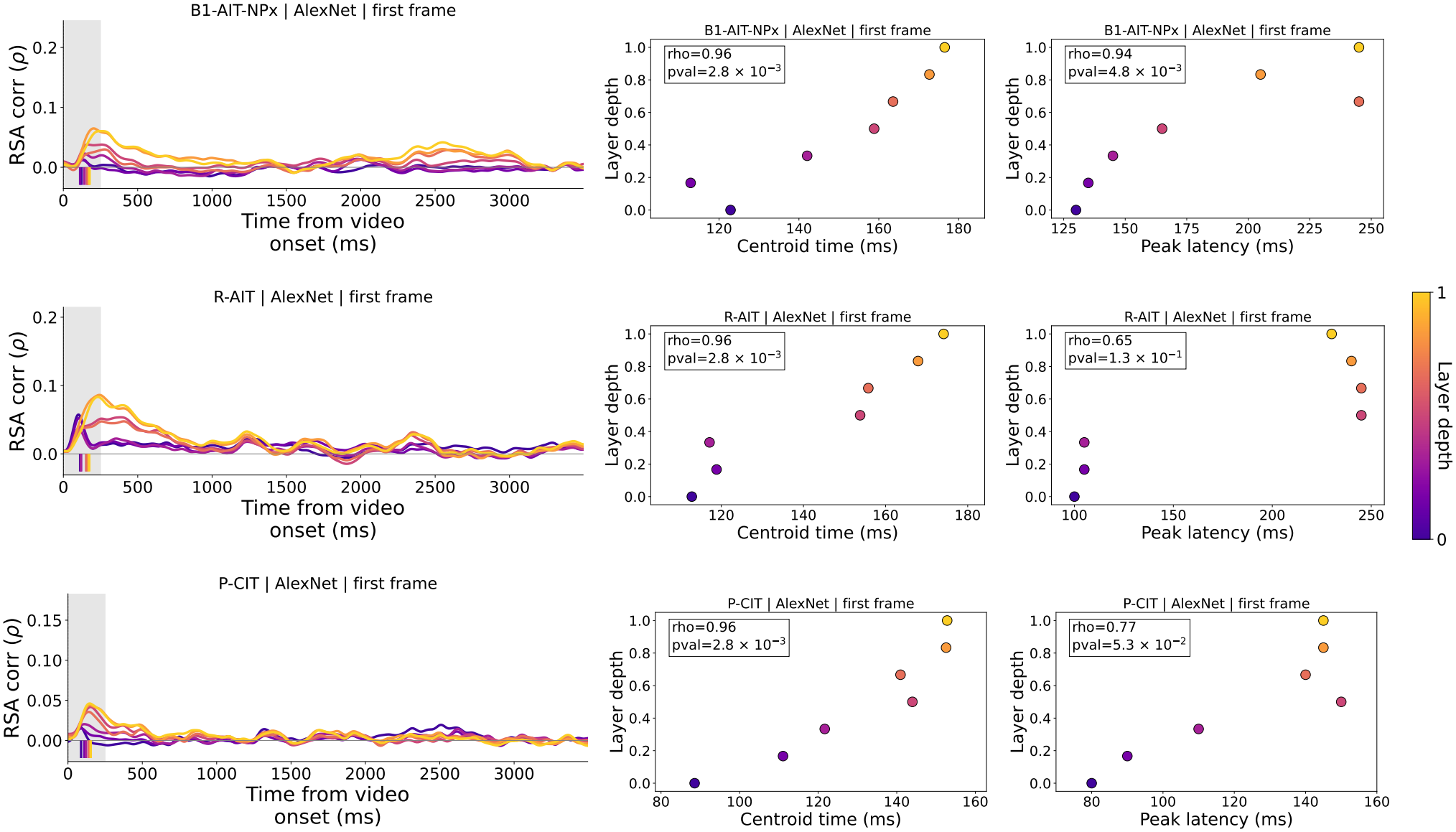
AlexNet first frame slice for each monkey (rows). Columns display: layer-wise similarity timecourses, temporal score scatterplots (centroids), temporal score scatterplots (peaks).

**Supplementary Figure 2:**
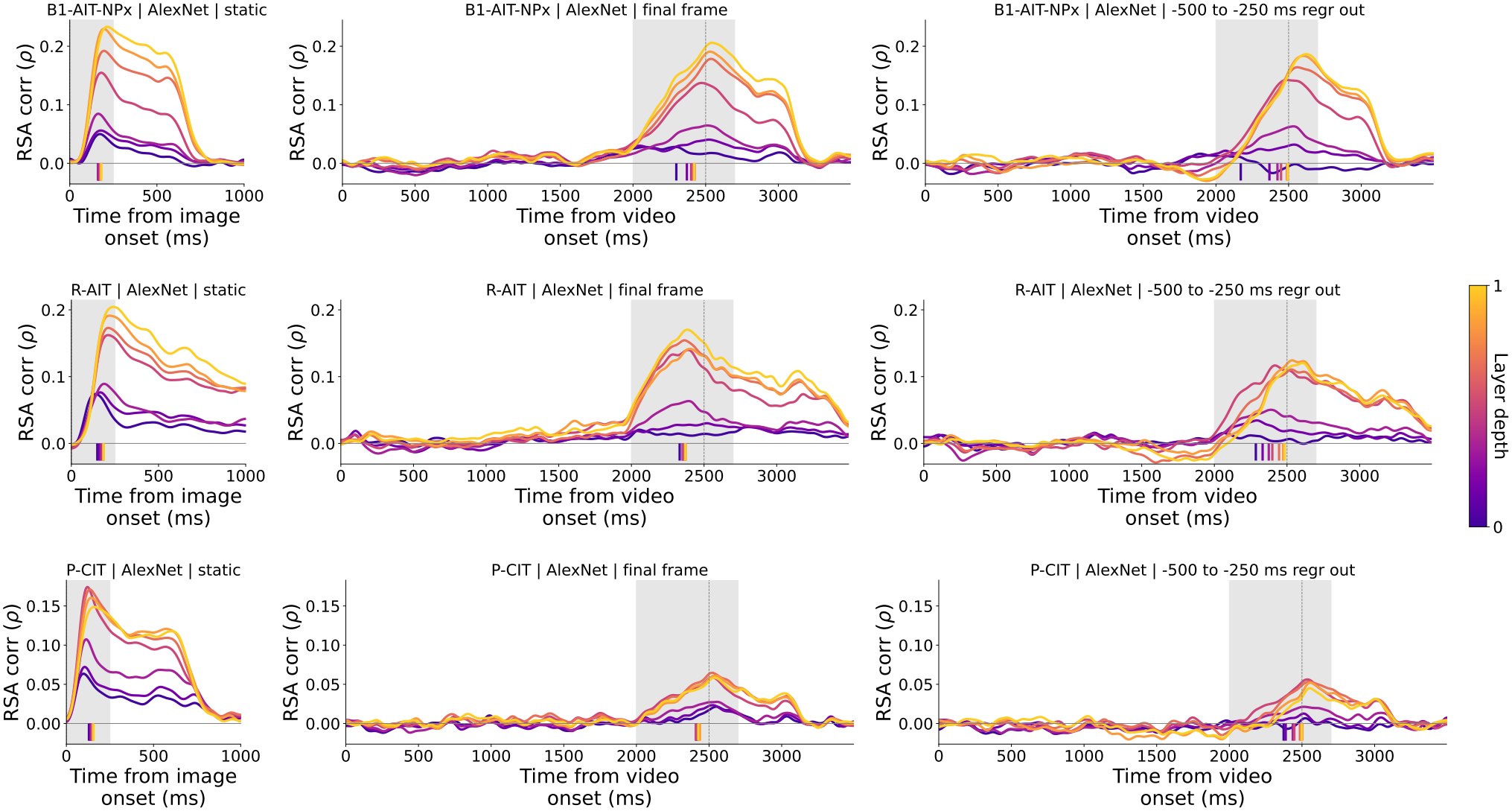
AlexNet layer-wise similarity timecourses for each monkey (rows). Columns display: static condition, final frame slice, final frame slice after regressing out the model features of the frames from -500 to -250 ms. Vertical sticks indicate the centroid of the timecourse computed in the shaded range.

**Supplementary Figure 3:**
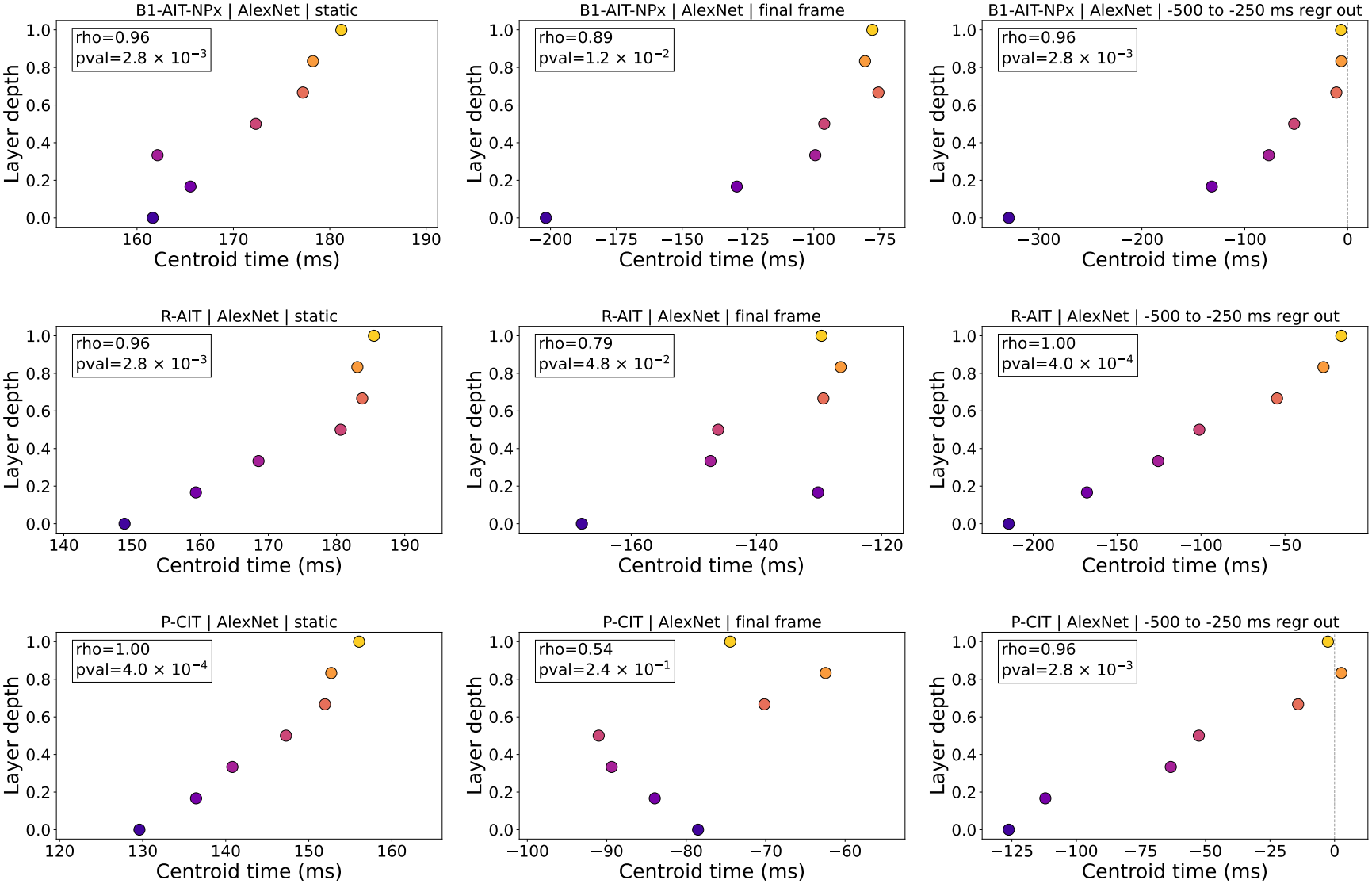
AlexNet temporal score scatterplots (centroids) for each monkey (rows). Columns display: static condition, final frame slice, final frame slice after regressing out the model features of the frames from -500 to -250 ms.

**Supplementary Figure 4:**
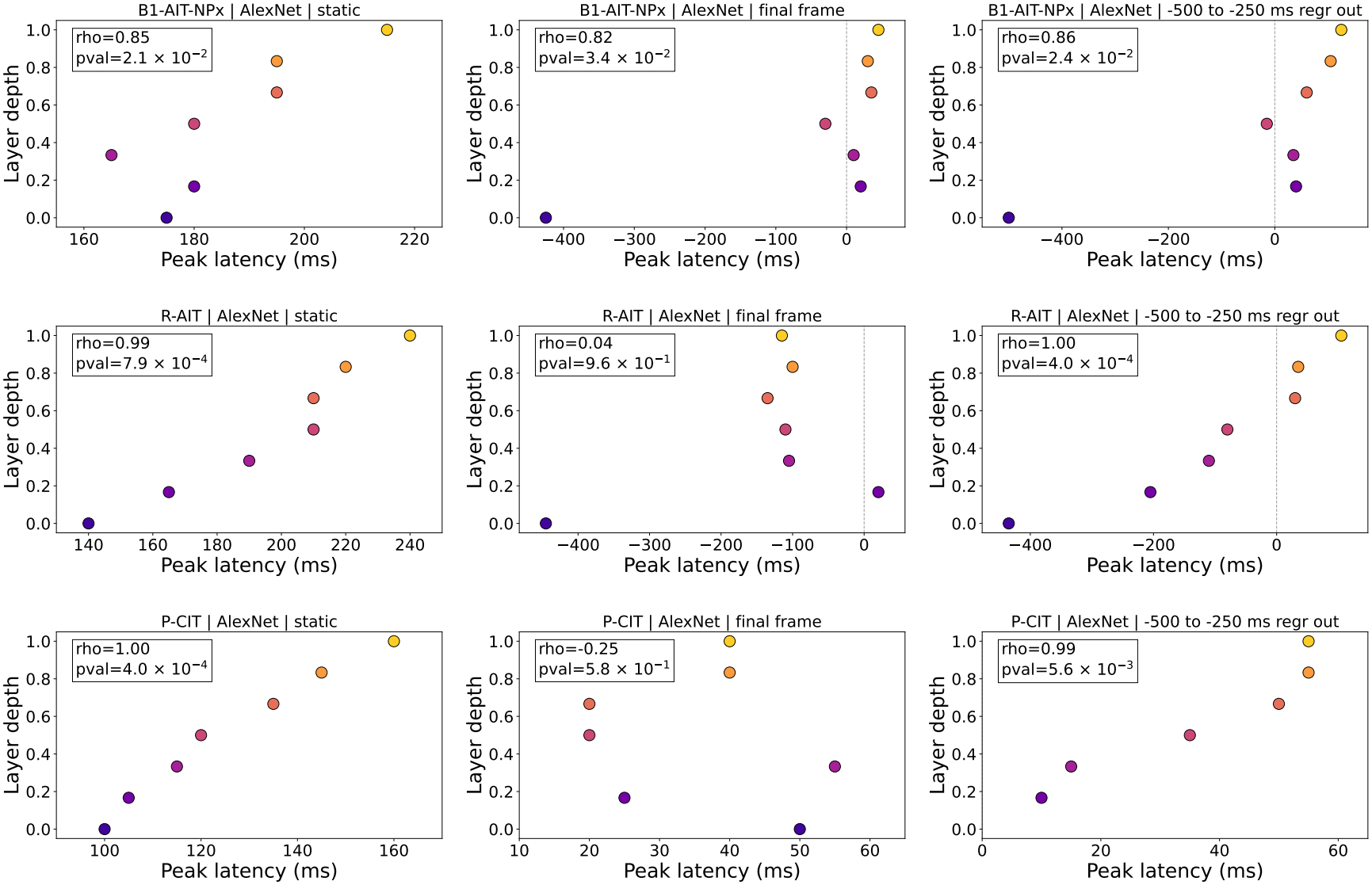
AlexNet temporal score scatterplots (peaks) for each monkey (rows). Columns display: static condition, final frame slice, final frame slice after regressing out the model features of the frames from -500 to -250 ms.

**Supplementary Figure 5:**
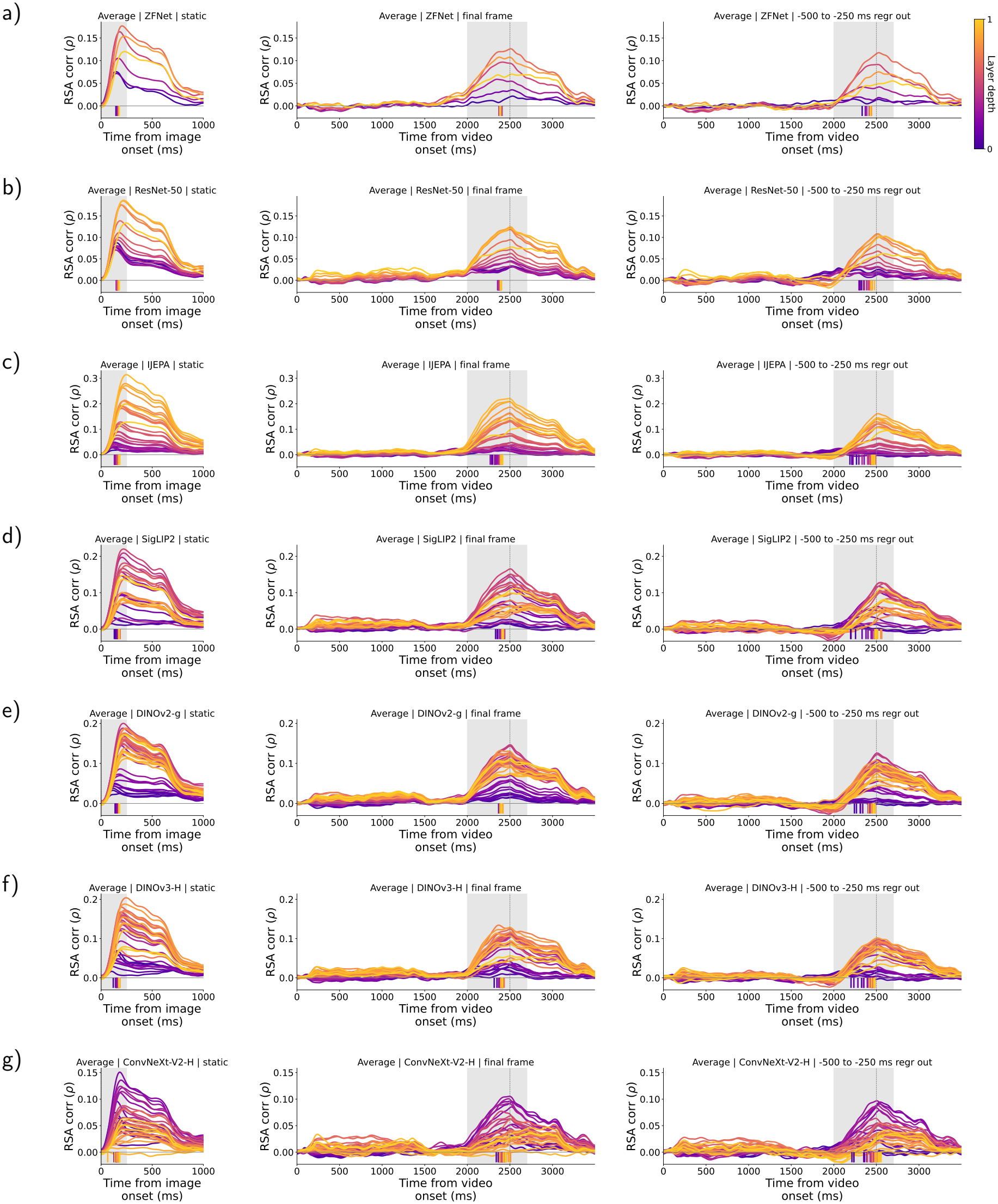
Representational timecourses for the static and dynamic conditions for the following ANNs: (a) ZFNet (7 layers), (b) ResNet-50 (16 layers), (c) I-JEPA (32 layers), (d) SigLIP2-so400m (27 layers), (e) DINOv2-g (40 layers), (f) DINOv3-H (32 layers), (g) ConvNeXt-V2-H (36 layers). Layer-wise similarity timecourses are averaged across the three monkeys. Columns display: static condition, final frame slice, final frame slice after regressing out the model features of the frames from -500 to -250 ms. For visualization purposes, after averaging, curves are smoothed with *σ =* 30ms. Vertical sticks indicate the centroid of the unsmoothed averaged timecourse computed in the shaded range.

**Supplementary Table 1:**
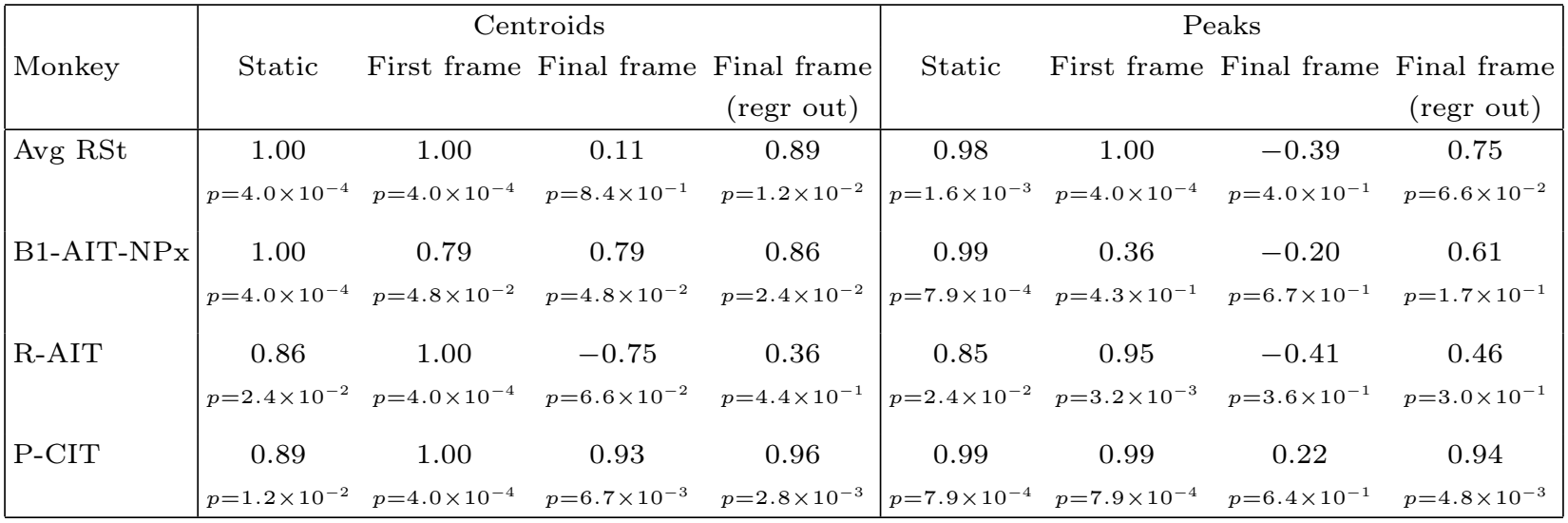
ZFNet temporal scores (7 layers) for each monkey and for the monkey-averaged timecourses (Avg RSt): Spearman *ρ b*etween layer depth and centroid time (Centroids) or peak latency (Peaks) across layers, with its p value below. Final frame (regr out): final frame slice after regressing out the model features of the frames from -500 to -250 ms.

|  | Centroids |  |  |  | Peaks |  |  |  |
| Monkey | Static | First frame | Final frame | Final frame<br>(regr out) | Static | First frame | Final frame | Final frame<br>(regr out) |
|---|---|---|---|---|---|---|---|---|
| Avg RSt | 1.00<br>*p*=4.0×10<sup>−4</sup> | 1.00<br>*p*=4.0×10<sup>−4</sup> | 0.11<br>*p*=8.4×10<sup>−1</sup> | 0.89<br>*p*=1.2×10<sup>−2</sup> | 0.98<br>*p*=1.6×10<sup>−3</sup> | 1.00<br>*p*=4.0×10<sup>−4</sup> | −0.39<br>*p*=4.0×10<sup>−1</sup> | 0.75<br>*p*=6.6×10<sup>−2</sup> |
| B1-AIT-NPx | 1.00<br>*p*=4.0×10<sup>−4</sup> | 0.79<br>*p*=4.8×10<sup>−2</sup> | 0.79<br>*p*=4.8×10<sup>−2</sup> | 0.86<br>*p*=2.4×10<sup>−2</sup> | 0.99<br>*p*=7.9×10<sup>−4</sup> | 0.36<br>*p*=4.3×10<sup>−1</sup> | −0.20<br>*p*=6.7×10<sup>−1</sup> | 0.61<br>*p*=1.7×10<sup>−1</sup> |
| R-AIT | 0.86<br>*p*=2.4×10<sup>−2</sup> | 1.00<br>*p*=4.0×10<sup>−4</sup> | −0.75<br>*p*=6.6×10<sup>−2</sup> | 0.36<br>*p*=4.4×10<sup>−1</sup> | 0.85<br>*p*=2.4×10<sup>−2</sup> | 0.95<br>*p*=3.2×10<sup>−3</sup> | −0.41<br>*p*=3.6×10<sup>−1</sup> | 0.46<br>*p*=3.0×10<sup>−1</sup> |
| P-CIT | 0.89<br>*p*=1.2×10<sup>−2</sup> | 1.00<br>*p*=4.0×10<sup>−4</sup> | 0.93<br>*p*=6.7×10<sup>−3</sup> | 0.96<br>*p*=2.8×10<sup>−3</sup> | 0.99<br>*p*=7.9×10<sup>−4</sup> | 0.99<br>*p*=7.9×10<sup>−4</sup> | 0.22<br>*p*=6.4×10<sup>−1</sup> | 0.94<br>*p*=4.8×10<sup>−3</sup> |

**Supplementary Table 2:**
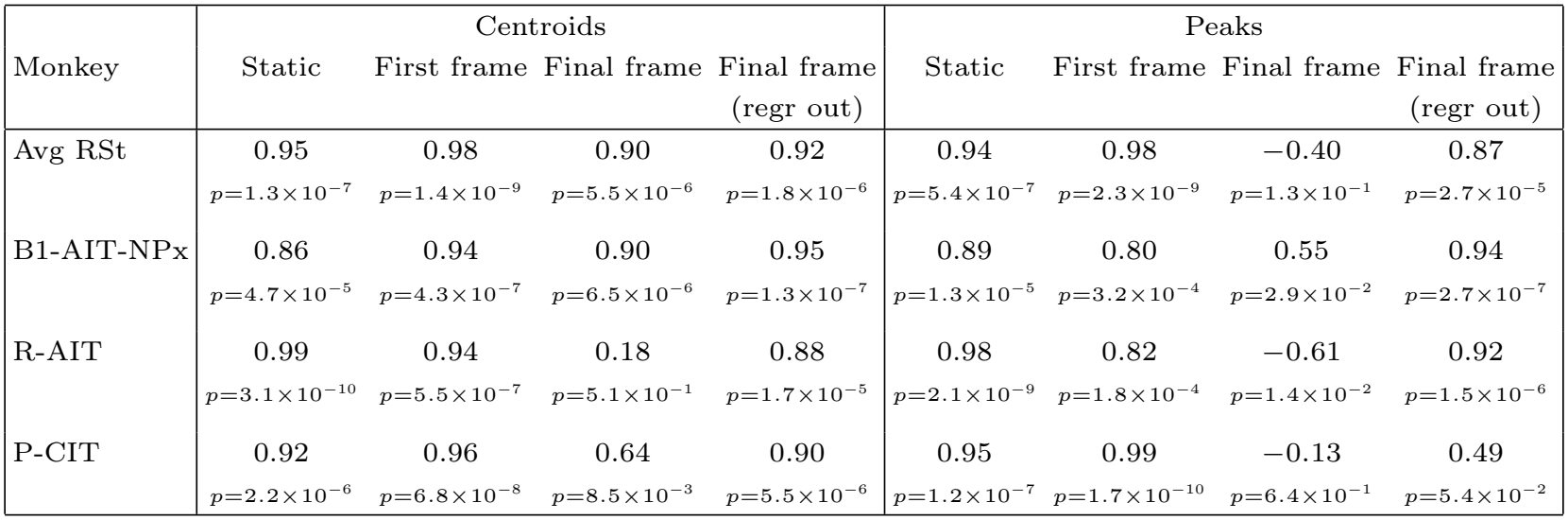
ResNet-50 temporal scores (16 layers) for each monkey and for the monkey-averaged timecourses (Avg RSt): Spearman *ρ b*etween layer depth and centroid time (Centroids) or peak latency (Peaks) across layers, with its p value below. Final frame (regr out): final frame slice after regressing out the model features of the frames from -500 to -250 ms.

**Supplementary Table 3:**
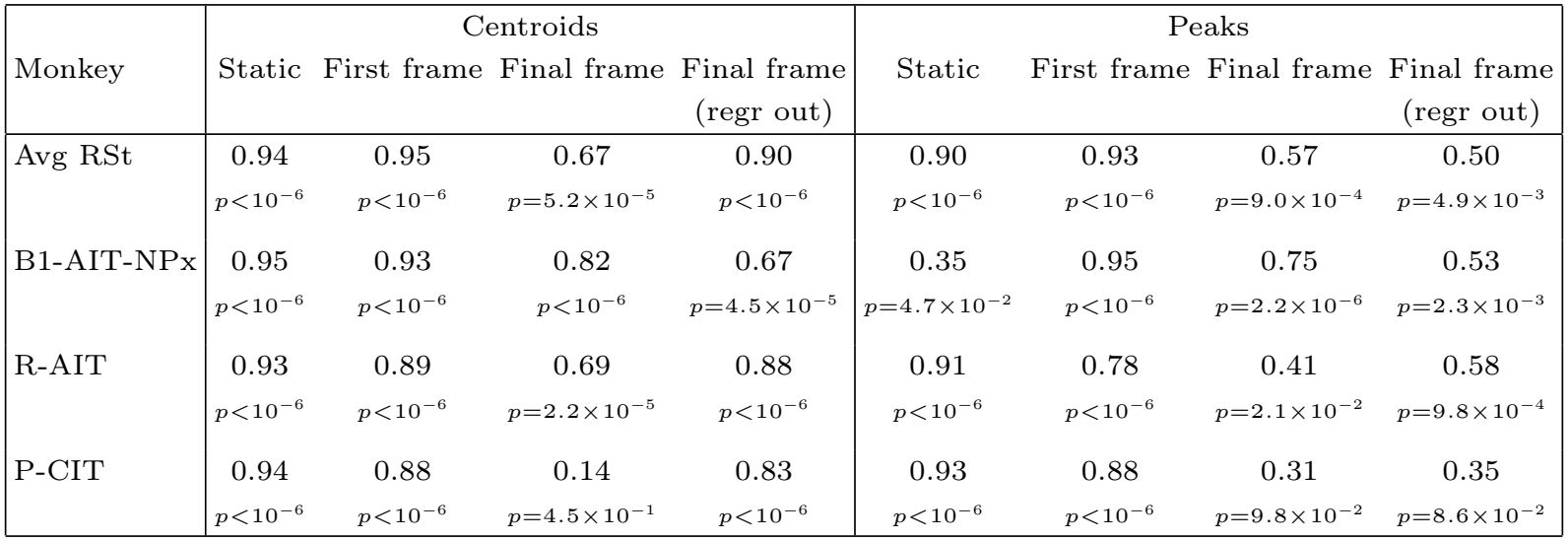
I-JEPA temporal scores (32 layers) for each monkey and for the monkey-averaged timecourses (Avg RSt): Spearman *ρ b*etween layer depth and centroid time (Centroids) or peak latency (Peaks) across layers, with its p value below. Final frame (regr out): final frame slice after regressing out the model features of the frames from -500 to -250 ms.

|  | Centroids |  |  |  | Peaks |  |  |  |
| Monkey | Static | First frame | Final frame | Final frame (regr out) | Static | First frame | Final frame | Final frame (regr out) |
|---|---|---|---|---|---|---|---|---|
| Avg RSt | 0.94<br>*p*<10<sup>−6</sup> | 0.95<br>*p*<10<sup>−6</sup> | 0.67<br>*p*=5.2×10<sup>−5</sup> | 0.90<br>*p*<10<sup>−6</sup> | 0.90<br>*p*<10<sup>−6</sup> | 0.93<br>*p*<10<sup>−6</sup> | 0.57<br>*p*=9.0×10<sup>−4</sup> | 0.50<br>*p*=4.9×10<sup>−3</sup> |
| B1-AIT-NPx | 0.95<br>*p*<10<sup>−6</sup> | 0.93<br>*p*<10<sup>−6</sup> | 0.82<br>*p*<10<sup>−6</sup> | 0.67<br>*p*=4.5×10<sup>−5</sup> | 0.35<br>*p*=4.7×10<sup>−2</sup> | 0.95<br>*p*<10<sup>−6</sup> | 0.75<br>*p*=2.2×10<sup>−6</sup> | 0.53<br>*p*=2.3×10<sup>−3</sup> |
| R-AIT | 0.93<br>*p*<10<sup>−6</sup> | 0.89<br>*p*<10<sup>−6</sup> | 0.69<br>*p*=2.2×10<sup>−5</sup> | 0.88<br>*p*<10<sup>−6</sup> | 0.91<br>*p*<10<sup>−6</sup> | 0.78<br>*p*<10<sup>−6</sup> | 0.41<br>*p*=2.1×10<sup>−2</sup> | 0.58<br>*p*=9.8×10<sup>−4</sup> |
| P-CIT | 0.94<br>*p*<10<sup>−6</sup> | 0.88<br>*p*<10<sup>−6</sup> | 0.14<br>*p*=4.5×10<sup>−1</sup> | 0.83<br>*p*<10<sup>−6</sup> | 0.93<br>*p*<10<sup>−6</sup> | 0.88<br>*p*<10<sup>−6</sup> | 0.31<br>*p*=9.8×10<sup>−2</sup> | 0.35<br>*p*=8.6×10<sup>−2</sup> |

**Supplementary Table 4:**
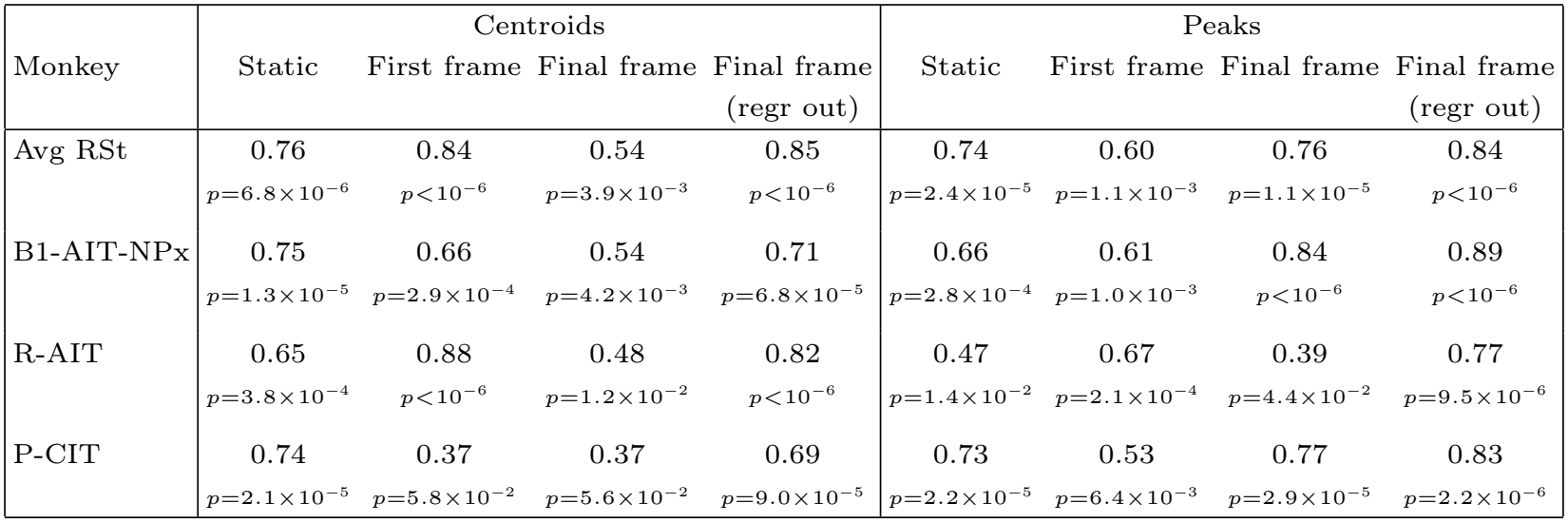
SigLIP2-so400m temporal scores (27 layers) for each monkey and for the monkey-averaged timecourses (Avg RSt): Spearman *ρ b*etween layer depth and centroid time (Centroids) or peak latency (Peaks) across layers, with its p value below. Final frame (regr out): final frame slice after regressing out the model features of the frames from -500 to -250 ms.

|  | Centroids |  |  |  | Peaks |  |  |  |
| Monkey | Static | First frame | Final frame | Final frame (regr out) | Static | First frame | Final frame | Final frame (regr out) |
|---|---|---|---|---|---|---|---|---|
| Avg RSt | 0.76<br>*p*=6.8×10<sup>-6</sup> | 0.84<br>*p*<10<sup>-6</sup> | 0.54<br>*p*=3.9×10<sup>-3</sup> | 0.85<br>*p*<10<sup>-6</sup> | 0.74<br>*p*=2.4×10<sup>-5</sup> | 0.60<br>*p*=1.1×10<sup>-3</sup> | 0.76<br>*p*=1.1×10<sup>-5</sup> | 0.84<br>*p*<10<sup>-6</sup> |
| B1-AIT-NPx | 0.75<br>*p*=1.3×10<sup>-5</sup> | 0.66<br>*p*=2.9×10<sup>-4</sup> | 0.54<br>*p*=4.2×10<sup>-3</sup> | 0.71<br>*p*=6.8×10<sup>-5</sup> | 0.66<br>*p*=2.8×10<sup>-4</sup> | 0.61<br>*p*=1.0×10<sup>-3</sup> | 0.84<br>*p*<10<sup>-6</sup> | 0.89<br>*p*<10<sup>-6</sup> |
| R-AIT | 0.65<br>*p*=3.8×10<sup>-4</sup> | 0.88<br>*p*<10<sup>-6</sup> | 0.48<br>*p*=1.2×10<sup>-2</sup> | 0.82<br>*p*<10<sup>-6</sup> | 0.47<br>*p*=1.4×10<sup>-2</sup> | 0.67<br>*p*=2.1×10<sup>-4</sup> | 0.39<br>*p*=4.4×10<sup>-2</sup> | 0.77<br>*p*=9.5×10<sup>-6</sup> |
| P-CIT | 0.74<br>*p*=2.1×10<sup>-5</sup> | 0.37<br>*p*=5.8×10<sup>-2</sup> | 0.37<br>*p*=5.6×10<sup>-2</sup> | 0.69<br>*p*=9.0×10<sup>-5</sup> | 0.73<br>*p*=2.2×10<sup>-5</sup> | 0.53<br>*p*=6.4×10<sup>-3</sup> | 0.77<br>*p*=2.9×10<sup>-5</sup> | 0.83<br>*p*=2.2×10<sup>-6</sup> |

**Supplementary Table 5:** DINOv2-g temporal scores (40 layers) for each monkey and for the monkey-averaged timecourses (Avg RSt): Spearman *ρ b*etween layer depth and centroid time (Centroids) or peak latency (Peaks) across layers, with its p value below. Final frame (regr out): final frame slice after regressing out the model features of the frames from -500 to -250 ms.

|  | Centroids |  |  |  | Peaks |  |  |  |
| Monkey | Static | First frame | Final frame | Final frame<br>(regr out) | Static | First frame | Final frame | Final frame<br>(regr out) |
|---|---|---|---|---|---|---|---|---|
| Avg RSt | 0.94 | 0.93 | 0.08 | 0.75 | 0.88 | 0.61 | −0.13 | 0.38 |
|  | *p*<10<sup>−6</sup> | *p*<10<sup>−6</sup> | *p*=6.1×10<sup>−1</sup> | *p*<10<sup>−6</sup> | *p*<10<sup>−6</sup> | *p*=5.2×10<sup>−5</sup> | *p*=4.3×10<sup>−1</sup> | *p*=2.0×10<sup>−2</sup> |
| B1-AIT-NPx | 0.95 | 0.85 | 0.22 | 0.63 | 0.72 | 0.62 | 0.32 | 0.29 |
|  | *p*<10<sup>−6</sup> | *p*<10<sup>−6</sup> | *p*=1.8×10<sup>−1</sup> | *p*=2.0×10<sup>−5</sup> | *p*<10<sup>−6</sup> | *p*=2.8×10<sup>−5</sup> | *p*=4.4×10<sup>−2</sup> | *p*=6.8×10<sup>−2</sup> |
| R-AIT | 0.81 | 0.93 | 0.04 | 0.79 | 0.71 | 0.71 | −0.33 | 0.50 |
|  | *p*<10<sup>−6</sup> | *p*<10<sup>−6</sup> | *p*=7.9×10<sup>−1</sup> | *p*<10<sup>−6</sup> | *p*<10<sup>−6</sup> | *p*<10<sup>−6</sup> | *p*=4.3×10<sup>−2</sup> | *p*=1.1×10<sup>−3</sup> |
| P-CIT | 0.83 | 0.85 | 0.01 | 0.55 | 0.82 | 0.77 | 0.46 | 0.60 |
|  | *p*<10<sup>−6</sup> | *p*<10<sup>−6</sup> | *p*=9.6×10<sup>−1</sup> | *p*=2.6×10<sup>−4</sup> | *p*<10<sup>−6</sup> | *p*<10<sup>−6</sup> | *p*=3.2×10<sup>−3</sup> | *p*=1.8×10<sup>−4</sup> |

**Supplementary Table 6:**
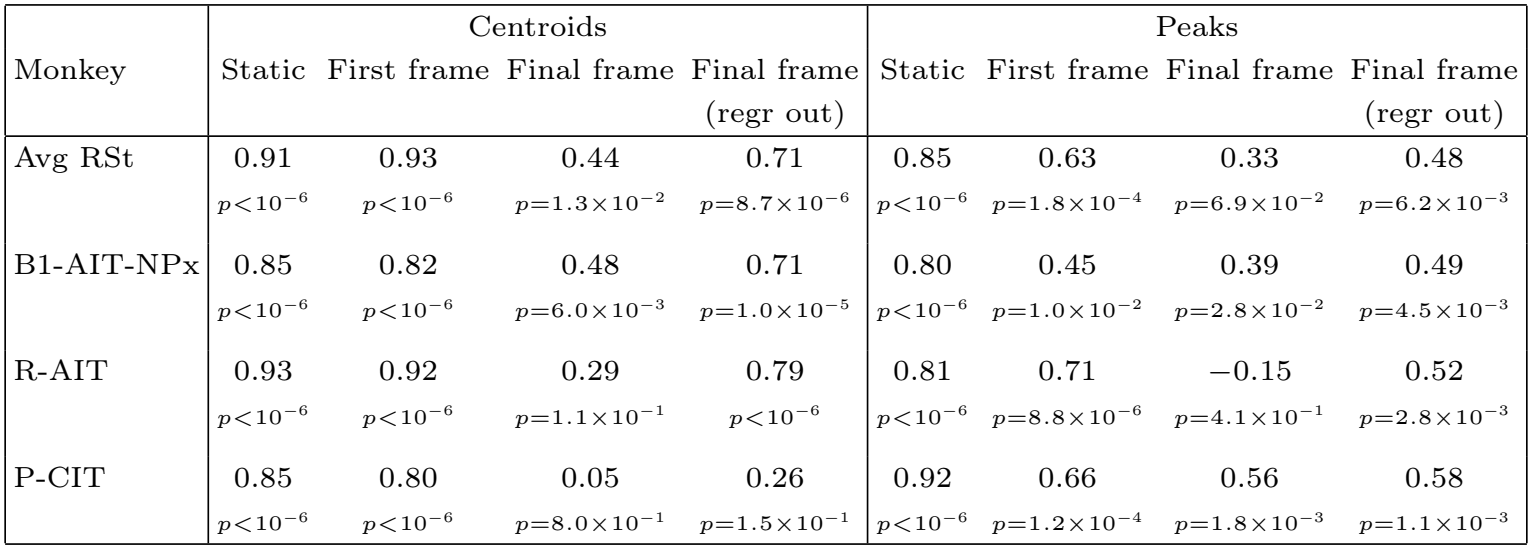
DINOv3-H temporal scores (32 layers) for each monkey and for the monkey-averaged timecourses (Avg RSt): Spearman *ρ b*etween layer depth and centroid time (Centroids) or peak latency (Peaks) across layers, with its p value below. Final frame (regr out): final frame slice after regressing out the model features of the frames from -500 to -250 ms.

| Monkey | Centroids |  |  |  | Peaks |  |  |  |
|  | Static | First frame | Final frame | Final frame (regr out) | Static | First frame | Final frame | Final frame (regr out) |
|---|---|---|---|---|---|---|---|---|
| Avg RSt | 0.91<br>*p*<10<sup>−6</sup> | 0.93<br>*p*<10<sup>−6</sup> | 0.44<br>*p*=1.3×10<sup>−2</sup> | 0.71<br>*p*=8.7×10<sup>−6</sup> | 0.85<br>*p*<10<sup>−6</sup> | 0.63<br>*p*=1.8×10<sup>−4</sup> | 0.33<br>*p*=6.9×10<sup>−2</sup> | 0.48<br>*p*=6.2×10<sup>−3</sup> |
| B1-AIT-NPx | 0.85<br>*p*<10<sup>−6</sup> | 0.82<br>*p*<10<sup>−6</sup> | 0.48<br>*p*=6.0×10<sup>−3</sup> | 0.71<br>*p*=1.0×10<sup>−5</sup> | 0.80<br>*p*<10<sup>−6</sup> | 0.45<br>*p*=1.0×10<sup>−2</sup> | 0.39<br>*p*=2.8×10<sup>−2</sup> | 0.49<br>*p*=4.5×10<sup>−3</sup> |
| R-AIT | 0.93<br>*p*<10<sup>−6</sup> | 0.92<br>*p*<10<sup>−6</sup> | 0.29<br>*p*=1.1×10<sup>−1</sup> | 0.79<br>*p*<10<sup>−6</sup> | 0.81<br>*p*<10<sup>−6</sup> | 0.71<br>*p*=8.8×10<sup>−6</sup> | −0.15<br>*p*=4.1×10<sup>−1</sup> | 0.52<br>*p*=2.8×10<sup>−3</sup> |
| P-CIT | 0.85<br>*p*<10<sup>−6</sup> | 0.80<br>*p*<10<sup>−6</sup> | 0.05<br>*p*=8.0×10<sup>−1</sup> | 0.26<br>*p*=1.5×10<sup>−1</sup> | 0.92<br>*p*<10<sup>−6</sup> | 0.66<br>*p*=1.2×10<sup>−4</sup> | 0.56<br>*p*=1.8×10<sup>−3</sup> | 0.58<br>*p*=1.1×10<sup>−3</sup> |

**Supplementary Table 7:**
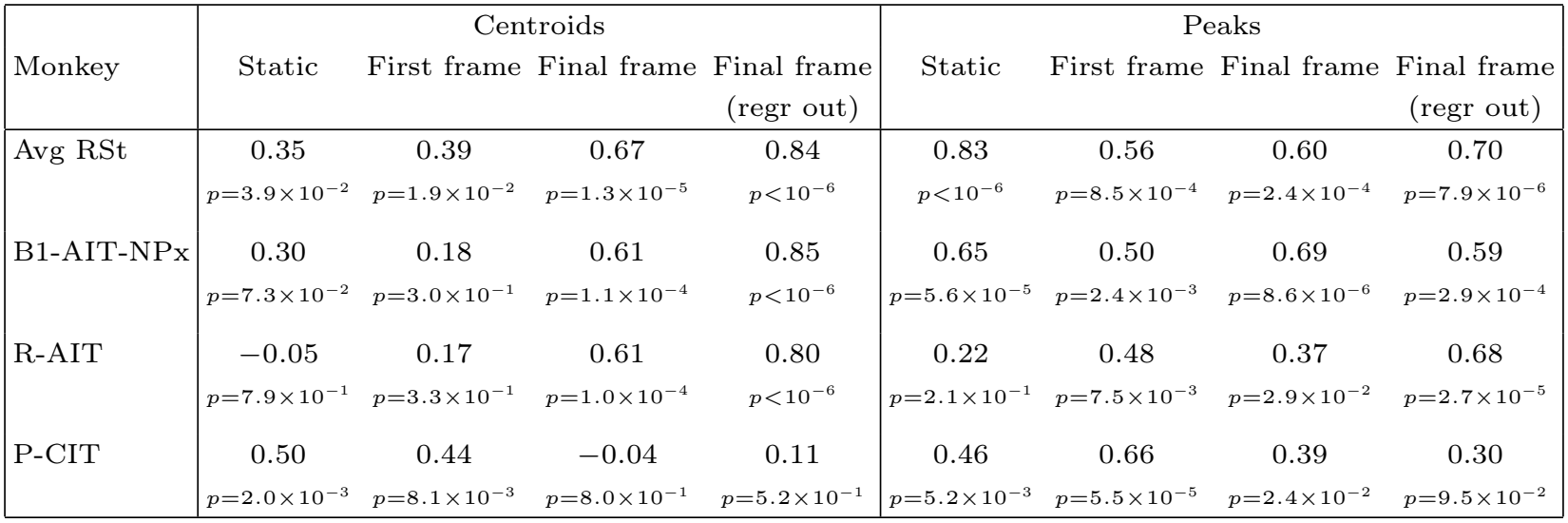
ConvNeXt-V2-H temporal scores (36 layers) for each monkey and for the monkey-averaged timecourses (Avg RSt): Spearman *ρ b*etween layer depth and centroid time (Centroids) or peak latency (Peaks) across layers, with its p value below. Final frame (regr out): final frame slice after regressing out the model features of the frames from -500 to -250 ms.

|  | Centroids |  |  |  | Peaks |  |  |  |
| Monkey | Static | First frame | Final frame | Final frame (regr out) | Static | First frame | Final frame | Final frame (regr out) |
|---|---|---|---|---|---|---|---|---|
| Avg RSt | 0.35<br>*p*=3.9×10<sup>−2</sup> | 0.39<br>*p*=1.9×10<sup>−2</sup> | 0.67<br>*p*=1.3×10<sup>−5</sup> | 0.84<br>*p*<10<sup>−6</sup> | 0.83<br>*p*<10<sup>−6</sup> | 0.56<br>*p*=8.5×10<sup>−4</sup> | 0.60<br>*p*=2.4×10<sup>−4</sup> | 0.70<br>*p*=7.9×10<sup>−6</sup> |
| B1-AIT-NPx | 0.30<br>*p*=7.3×10<sup>−2</sup> | 0.18<br>*p*=3.0×10<sup>−1</sup> | 0.61<br>*p*=1.1×10<sup>−4</sup> | 0.85<br>*p*<10<sup>−6</sup> | 0.65<br>*p*=5.6×10<sup>−5</sup> | 0.50<br>*p*=2.4×10<sup>−3</sup> | 0.69<br>*p*=8.6×10<sup>−6</sup> | 0.59<br>*p*=2.9×10<sup>−4</sup> |
| R-AIT | −0.05<br>*p*=7.9×10<sup>−1</sup> | 0.17<br>*p*=3.3×10<sup>−1</sup> | 0.61<br>*p*=1.0×10<sup>−4</sup> | 0.80<br>*p*<10<sup>−6</sup> | 0.22<br>*p*=2.1×10<sup>−1</sup> | 0.48<br>*p*=7.5×10<sup>−3</sup> | 0.37<br>*p*=2.9×10<sup>−2</sup> | 0.68<br>*p*=2.7×10<sup>−5</sup> |
| P-CIT | 0.50<br>*p*=2.0×10<sup>−3</sup> | 0.44<br>*p*=8.1×10<sup>−3</sup> | −0.04<br>*p*=8.0×10<sup>−1</sup> | 0.11<br>*p*=5.2×10<sup>−1</sup> | 0.46<br>*p*=5.2×10<sup>−3</sup> | 0.66<br>*p*=5.5×10<sup>−5</sup> | 0.39<br>*p*=2.4×10<sup>−2</sup> | 0.30<br>*p*=9.5×10<sup>−2</sup> |

**Supplementary Figure 6:**
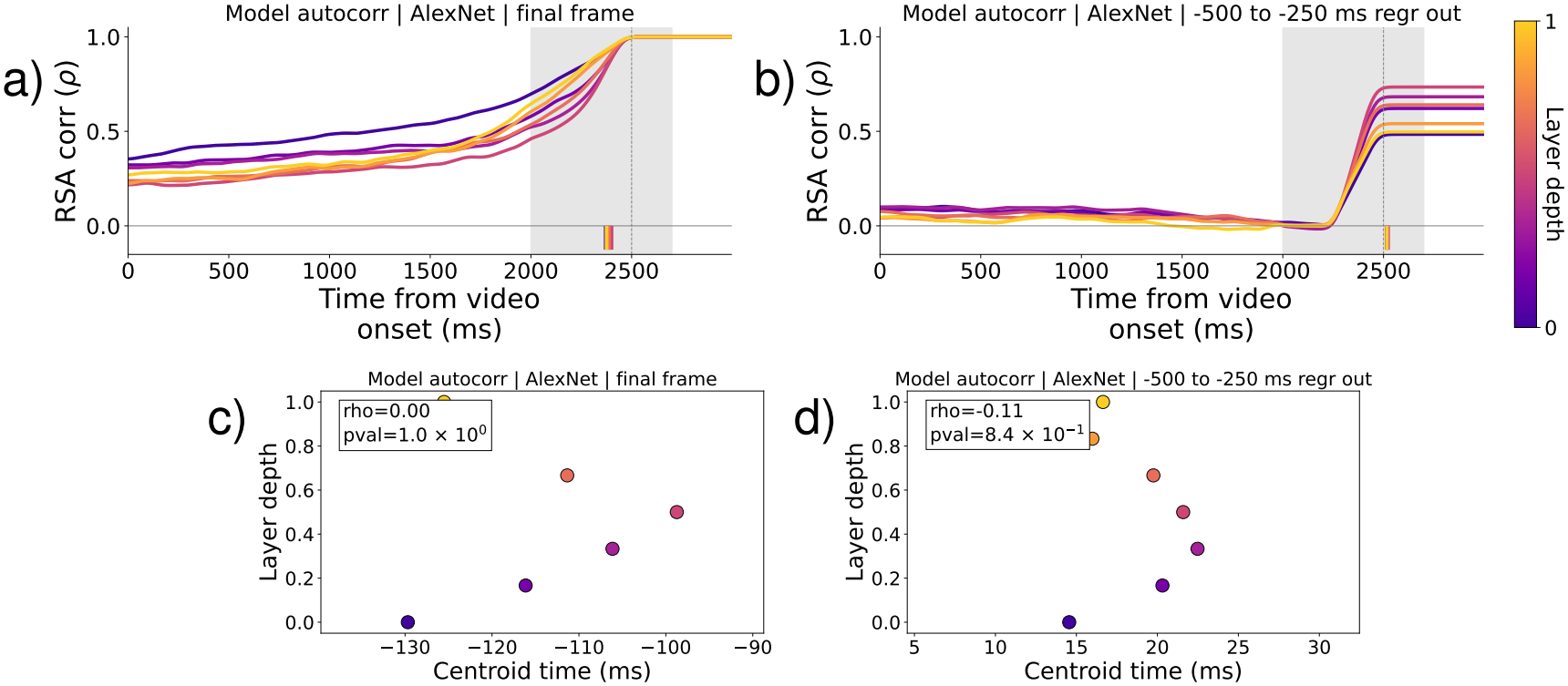
AlexNet model autocorrelation: the final-frame model RDM of each layer correlated with the same layer’s model RDM timecourse. (a) final frame; (b) final frame after regressing out the model features of the frames from -500 to -250 ms; (c, d) corresponding temporal score scatterplots (centroids). For visualization purposes, curves are smoothed with *σ =* 30ms. Vertical sticks indicate the centroid of the unsmoothed timecourse computed in the shaded range.

**Supplementary Table 8:**
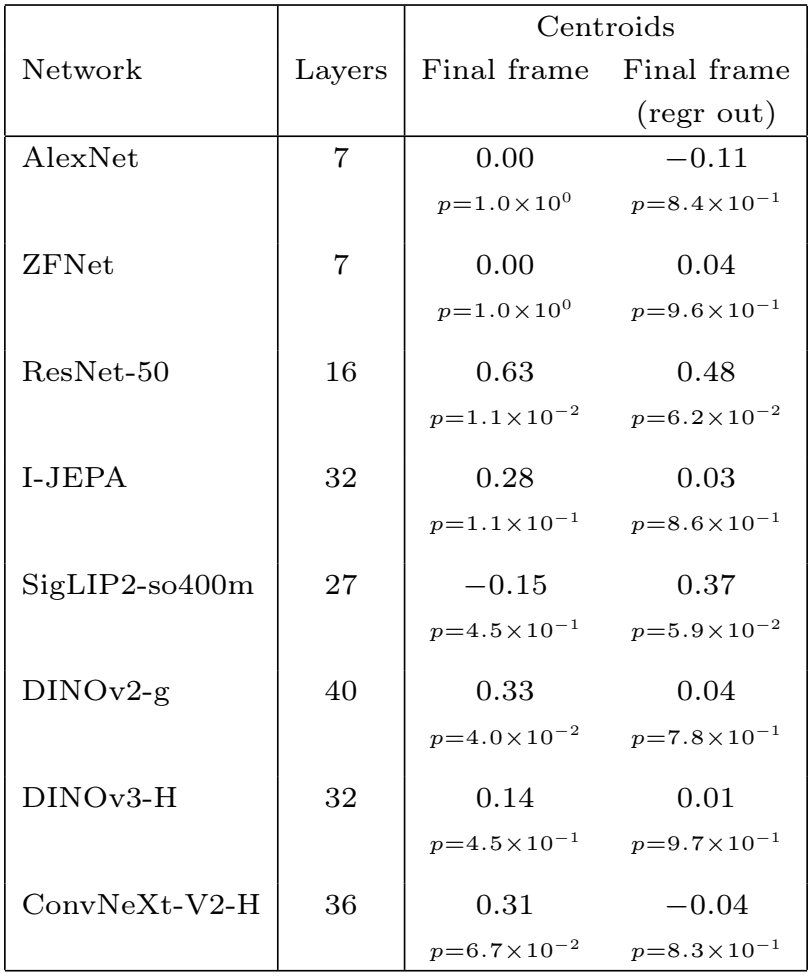
Model autocorrelation temporal scores for every network: Spearman *ρ b*etween layer depth and centroid time across layers, with its p value below, when the final-frame model RDM of each layer is correlated with the same layer’s model RDM timecourse. Final frame: raw final-frame model RDM; Final frame (regr out): after regressing out the model features of the frames from -500 to -250 ms (see Supplementary Fig. 6).

|  |  | Centroids |  |
| Network | Layers | Final frame | Final frame (regr out) |
|---|---|---|---|
| AlexNet | 7 | 0.00<br>*p*=1.0×10<sup>0</sup> | −0.11<br>*p*=8.4×10<sup>−1</sup> |
| ZFNet | 7 | 0.00<br>*p*=1.0×10<sup>0</sup> | 0.04<br>*p*=9.6×10<sup>−1</sup> |
| ResNet-50 | 16 | 0.63<br>*p*=1.1×10<sup>−2</sup> | 0.48<br>*p*=6.2×10<sup>−2</sup> |
| I-JEPA | 32 | 0.28<br>*p*=1.1×10<sup>−1</sup> | 0.03<br>*p*=8.6×10<sup>−1</sup> |
| SigLIP2-so400m | 27 | −0.15<br>*p*=4.5×10<sup>−1</sup> | 0.37<br>*p*=5.9×10<sup>−2</sup> |
| DINOv2-g | 40 | 0.33<br>*p*=4.0×10<sup>−2</sup> | 0.04<br>*p*=7.8×10<sup>−1</sup> |
| DINOv3-H | 32 | 0.14<br>*p*=4.5×10<sup>−1</sup> | 0.01<br>*p*=9.7×10<sup>−1</sup> |
| ConvNeXt-V2-H | 36 | 0.31<br>*p*=6.7×10<sup>−2</sup> | −0.04<br>*p*=8.3×10<sup>−1</sup> |

**Supplementary Figure 7:**
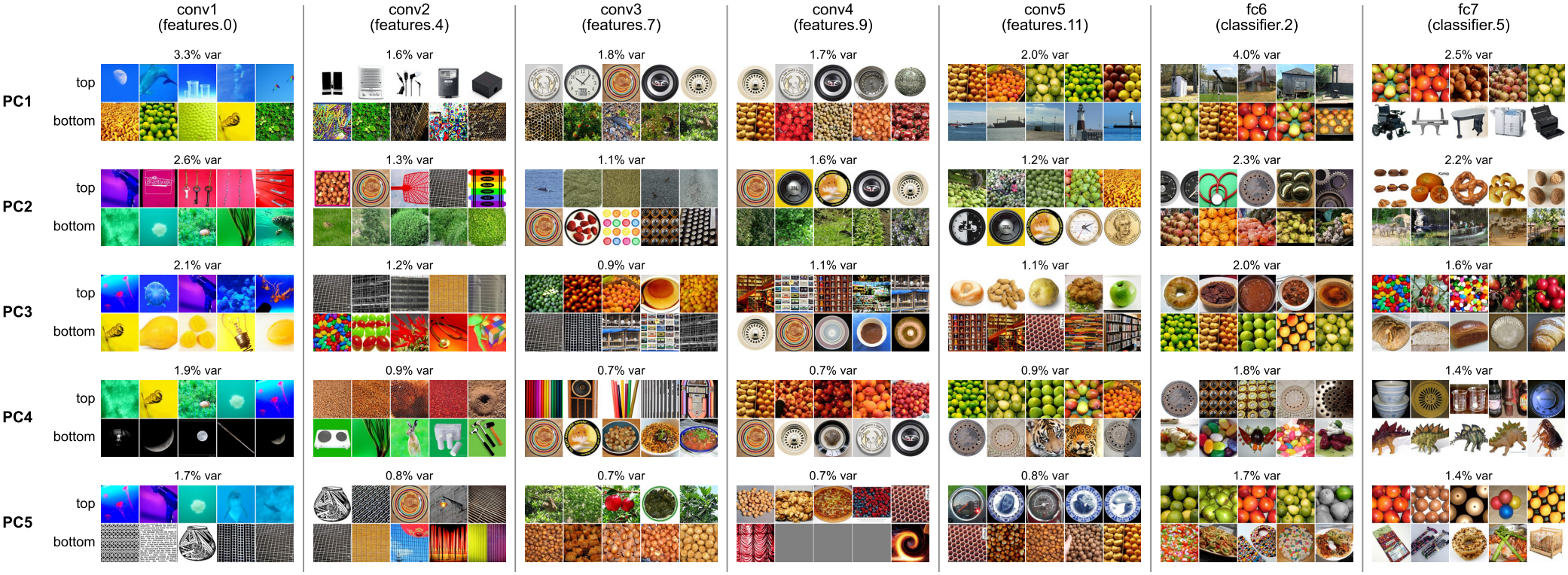
Ecoset principal components of AlexNet. Columns are layers (conv1 output and ReLU outputs from conv2 to fc7) and rows the first five principal components fitted on the ecoset validation and test sets (56.5k images; activations first reduced to 10,000 dimensions with sparse random projection, see section 4.3.3). For each layer and component, the five ecoset images with the highest (top) and lowest (bottom) projection are shown, together with the percentage of variance explained by that component. Gray patches cover human faces.

**Supplementary Figure 8:**
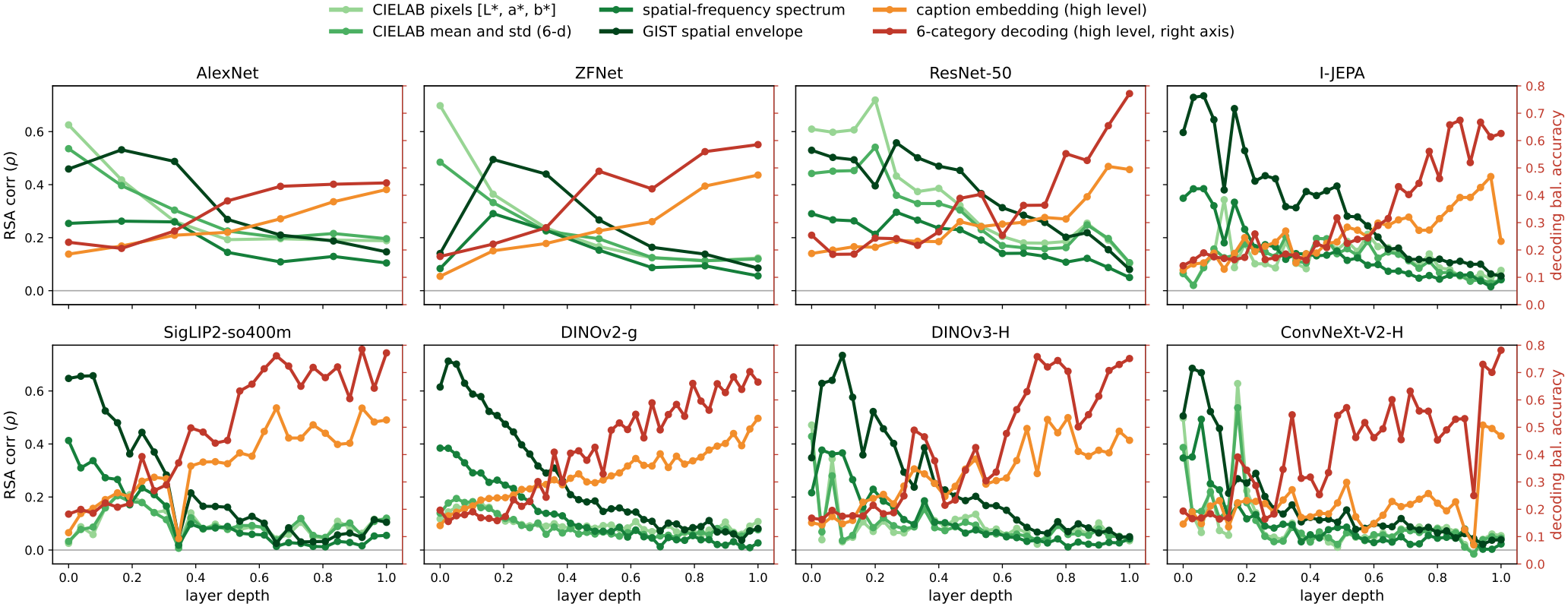
Low- and high-level image properties across the layers of AlexNet, ZFNet, ResNet-50, I-JEPA, SigLIP2-so400m, DINOv2-g, DINOv3-H and ConvNeXt-V2-H, computed on the layer activations projected onto the first 1000 ecoset principal components, for the 100 static images (92 for decoding; see section 4.3.3). Left axis: RSA correlation (Spearman *ρ)* between the RDM of each layer and the RDM of each low-level descriptor (CIELAB pixels, CIELAB mean and standard deviation, spatial-frequency spectrum, GIST; green) and of the caption embeddings (high level; orange). Right axis: balanced accuracy of the 6-category decoding from each layer (high level; red; chance level = 1*/6*).

**Supplementary Figure 9:**
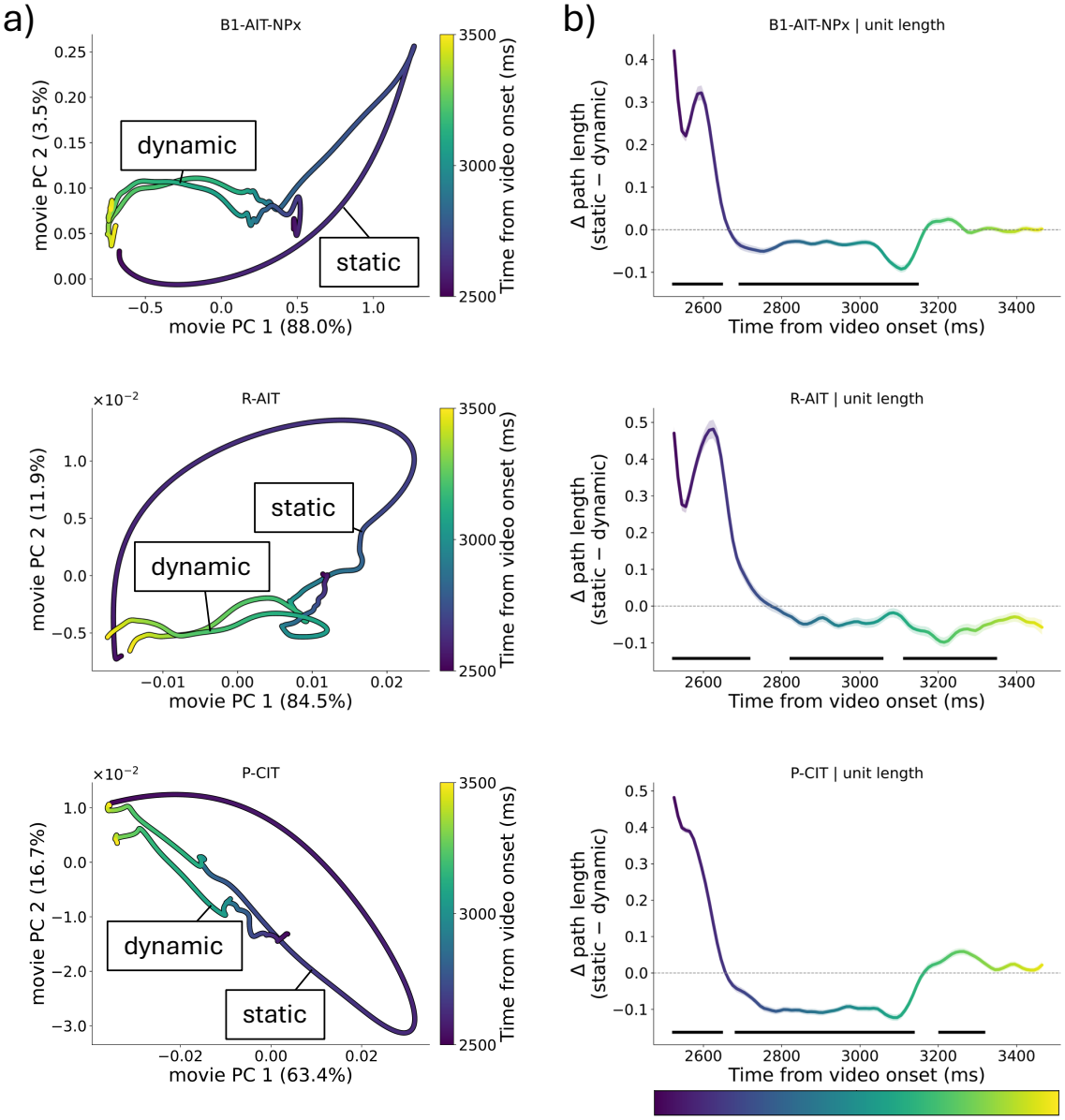
(a) Same as Fig. 6a, with trajectories projected onto the first two principal components of the dynamic response. (b) Path length difference (static *−* dynamic) as in Fig. 6b, after scaling the population vector of every stimulus to unit length at every timepoint. The shaded area is the SEM across stimuli. Horizontal bars indicate clusters of significant mass (p < 0.001).

## Footnotes

1 For Raman et al. (2023) this holds true for neurons in the dorsal bank/fundus of the superior temporal sulcus, while a better correspondence is found in the ventral bank/sulcus.

## References

Aizenbud, I., Audette, N., Auksztulewicz, R., Basinski, K., Bastos, A. M., Berry, M., Canales-Johnson, A., Choi, H., Clopath, C., Cohen, U., Costa, R. P., De Filippo, R., Doronin, R., Durand, S., Errington, S. P., Gavornik, J. P., Gillon, C. J., Granier, A., Hamm, J. P., … Xiong, Y. S. (2025). Neural mechanisms of predictive processing: A collaborative community experiment through the OpenScope program. 10.48550/ARXIV.2504.09614

Assran, M., Duval, Q., Misra, I., Bojanowski, P., Vincent, P., Rabbat, M., LeCun, Y., & Ballas, N. (2023). Self-supervised learning from images with a joint-embedding predictive architecture. 10.48550/ARXIV.2301.08243

Bai, S., Chen, K., Liu, X., Wang, J., Ge, W., Song, S., Dang, K., Wang, P., Wang, S., Tang, J., Zhong, H., Zhu, Y., Yang, M., Li, Z., Wan, J., Wang, P., Ding, W., Fu, Z., Xu, Y., … Lin, J. (2025). Qwen2.5-VL Technical Report. 10.48550/ARXIV.2502.13923

Birk, M., Tesio, A., De Vries, I., & Wurm, M. (2025). Testing predicting coding using MEG-based dynamic RSA. Journal of Vision, 25 (9), 2211. 10.1167/jov.25.9.2211

Brosch, M., Bauer, R., & Eckhorn, R. (1995). Synchronous High-frequency Oscillations in Cat Area 18. European Journal of Neuroscience, 7 (1), 86–95. 10.1111/j.1460-9568.1995.tb01023.x

Chen, X., Wang, F., Fernandez, E., & Roelfsema, P. R. (2020). Shape perception via a high-channel-count neuropros-thesis in monkey visual cortex. Science, 370 (6521), 1191–1196. 10.1126/science.abd7435

Cunningham, J. P., & Yu, B. M. (2014). Dimensionality reduction for large-scale neural recordings. Nature Neuro-science, 17 (11), 1500–1509. 10.1038/nn.3776

De Lange, F. P., Heilbron, M., & Kok, P. (2018). How Do Expectations Shape Perception? Trends in Cognitive Sciences, 22 (9), 764–779. 10.1016/j.tics.2018.06.002

De Vries, I. E. J., De Lange, F. P., & Wurm, M. F. (2026, June 23). Hierarchical priors enable neural prediction of perceived biological motion. 10.7554/eLife.111118.1

De Vries, I. E. J., & Wurm, M. F. (2023). Predictive neural representations of naturalistic dynamic input. Nat Commun, 14 (1), 3858. 10.1038/s41467-023-39355-y

DiCarlo, J. J., & Cox, D. D. (2007). Untangling invariant object recognition. Trends in Cognitive Sciences, 11 (8), 333–341. 10.1016/j.tics.2007.06.010

DiCarlo, J. J., Zoccolan, D., & Rust, N. C. (2012). How does the brain solve visual object recognition? Neuron, 73 (3), 415–434. 10.1016/j.neuron.2012.01.010

Dong, D. W., & Atick, J. J. (1995). Statistics of natural time-varying images. Network: Computation in Neural Systems, 6 (3), 345–358. 10.1088/0954-898X_6_3_003

Dorszewski, T., Tětková, L., Jenssen, R., Hansen, L. K., & Wickstrøm, K. K. (2025). From colors to classes: Emergence of concepts in vision transformers. 10.48550/ARXIV.2503.24071

Dunnhofer, M., De Dieu Uwisengeyimana, J., & Kar, K. (2026, March 18). Motion-dependent object perception reveals limits of current video neural networks. 10.64898/2026.03.15.711964

Dunnhofer, M., Micheloni, C., & Kar, K. (2026a). Better, but not sufficient: Testing video ANNs against macaque IT dynamics. 10.48550/ARXIV.2601.03392

Dunnhofer, M., Micheloni, C., & Kar, K. (2026b, August 24). Primate vision reveals a missing principle for robust dynamic AI. 10.48550/arXiv.2608.23790

Dunnhofer, M., Wehrheim, M., Ramezanpour, H., Muzellec, S., & Kar, K. (2026, January 18). Modeling dynamic computations in the primate ventral visual stream. 10.48550/arXiv.2601.12258

Friston, K. (2003). Learning and inference in the brain. Neural Networks, 16 (9), 1325–1352. 10.1016/j.neunet.2003.06.005

Friston, K. (2010). The free-energy principle: A unified brain theory? Nature Reviews Neuroscience, 11 (2), 127–138. 10.1038/nrn2787

Ghiasi, A., Kazemi, H., Borgnia, E., Reich, S., Shu, M., Goldblum, M., Wilson, A. G., & Goldstein, T. (2022). What do vision transformers learn? a visual exploration. 10.48550/ARXIV.2212.06727

Goldstein, A., Ham, E., Schain, M., Nastase, S. A., Aubrey, B., Zada, Z., Grinstein-Dabush, A., Gazula, H., Feder, A., Doyle, W., Devore, S., Dugan, P., Friedman, D., Brenner, M., Hassidim, A., Matias, Y., Devinsky, O., Siegelman, N., Flinker, A., … Hasson, U. (2025). Temporal structure of natural language processing in the human brain corresponds to layered hierarchy of large language models. Nat Commun, 16 (1), 10529. 10.1038/s41467-025-65518-0

Güçlü, U., & Van Gerven, M. A. J. (2015). Deep neural networks reveal a gradient in the complexity of neural representations across the ventral stream. Journal of Neuroscience, 35 (27), 10005–10014. 10.1523/JNEUROSCI.5023-14.2015

Hasson, U., Yang, E., Vallines, I., Heeger, D. J., & Rubin, N. (2008). A Hierarchy of Temporal Receptive Windows in Human Cortex. The Journal of Neuroscience, 28 (10), 2539–2550. 10.1523/JNEUROSCI.5487-07.2008

He, K., Zhang, X., Ren, S., & Sun, J. (2015). Deep Residual Learning for Image Recognition. 10.48550/ARXIV.1512.03385

Huang, A., Ostrow, M., Singh, S. H., Kozachkov, L., Fiete, I., & Rajan, K. (2025). InputDSA: Demixing then Comparing Recurrent and Externally Driven Dynamics. 10.48550/ARXIV.2510.25943

Ingrosso, A., & Goldt, S. (2022). Data-driven emergence of convolutional structure in neural networks. Proc. Natl. Acad. Sci. U.S.A., 119 (40), e2201854119. 10.1073/pnas.2201854119

Kar, K., Kubilius, J., Schmidt, K., Issa, E. B., & DiCarlo, J. J. (2019). Evidence that recurrent circuits are critical to the ventral stream’s execution of core object recognition behavior. Nat Neurosci, 22 (6), 974–983. 10.1038/s41593-019-0392-5

Kietzmann, T. C., Spoerer, C. J., Sörensen, L. K. A., Cichy, R. M., Hauk, O., & Kriegeskorte, N. (2019). Recurrence is required to capture the representational dynamics of the human visual system. Proc. Natl. Acad. Sci. U.S.A., 116 (43), 21854–21863. 10.1073/pnas.1905544116

Kriegeskorte, N., Mur, M., & Bandettini, P. (2008). Representational similarity analysis - connecting the branches of systems neuroscience. Frontiers in Systems Neuroscience, 2, 4. 10.3389/neuro.06.004.2008

Krizhevsky, A., Sutskever, I., & Hinton, G. E. (2012). ImageNet Classification with Deep Convolutional Neural Networks. In F. Pereira, C. J. Burges, L. Bottou, & K. Weinberger (Eds.), Advances in Neural Information Processing Systems (Vol. 25). Curran Associates, Inc. https://proceedings.neurips.cc/paper_files/paper/2012/file/c399862d3b9d6b76c8436e924a68c45b-Paper.pdf

Lee, T. S., & Mumford, D. (2003). Hierarchical Bayesian inference in the visual cortex. Journal of the Optical Society of America A, 20 (7), 1434. 10.1364/JOSAA.20.001434

Legatt, A. D., Arezzo, J., & Vaughan, H. G. (1980). Averaged multiple unit activity as an estimate of phasic changes in local neuronal activity: Effects of volume-conducted potentials. Journal of Neuroscience Methods, 2 (2), 203–217. 10.1016/0165-0270(80)90061-8

Li, P., Hastie, T. J., & Church, K. W. (2006). Very sparse random projections. Proceedings of the 12th ACM SIGKDD international conference on Knowledge discovery and data mining, 287–296. 10.1145/1150402.1150436

McMahon, D. B. T., Bondar, I. V., Afuwape, O. A. T., Ide, D. C., & Leopold, D. A. (2014). One month in the life of a neuron: Longitudinal single-unit electrophysiology in the monkey visual system. Journal of Neurophysiology, 112 (7), 1748–1762. 10.1152/jn.00052.2014

Mehrer, J., Spoerer, C. J., Jones, E. C., Kriegeskorte, N., & Kietzmann, T. C. (2021). An ecologically motivated image dataset for deep learning yields better models of human vision. Proceedings of the National Academy of Sciences, 118 (8), e2011417118. 10.1073/pnas.2011417118

Montesinos, S., Japee, S., Teichmann, L., & Baker, C. I. (2026, December). Limited Generalization of Visual Representations from Static to Dynamic Conditions. 10.64898/2026.12.10.773048

Nayebi, A., Sagastuy-Brena, J., Bear, D. M., Kar, K., Kubilius, J., Ganguli, S., Sussillo, D., DiCarlo, J. J., & Yamins, D. L. K. (2022). Recurrent connections in the primate ventral visual stream mediate a trade-off between task performance and network size during core object recognition. Neural Computation, 34 (8), 1652–1675. 10.1162/neco_a_01506

Olah, C., Mordvintsev, A., & Schubert, L. (2017). Feature visualization. Distill, 2 (11). 10.23915/distill.00007

Oliva, A., & Torralba, A. (2001). Modeling the Shape of the Scene: A Holistic Representation of the Spatial Envelope. International Journal of Computer Vision, 42 (3), 145–175. 10.1023/A:1011139631724

Op De Beeck, H. P. (2010). Against hyperacuity in brain reading: Spatial smoothing does not hurt multivariate fMRI analyses? NeuroImage, 49 (3), 1943–1948. 10.1016/j.neuroimage.2009.02.047

Oquab, M., Darcet, T., Moutakanni, T., Vo, H., Szafraniec, M., Khalidov, V., Fernandez, P., Haziza, D., Massa, F., El-Nouby, A., Assran, M., Ballas, N., Galuba, W., Howes, R., Huang, P.-Y., Li, S.-W., Misra, I., Rabbat, M., Sharma, V., … Bojanowski, P. (2023). DINOv2: Learning Robust Visual Features without Supervision. 10.48550/ARXIV.2304.07193

Ostrow, M., Eisen, A., Kozachkov, L., & Fiete, I. (2023). Beyond Geometry: Comparing the Temporal Structure of Computation in Neural Circuits with Dynamical Similarity Analysis. Advances in Neural Information Processing Systems 36, 33824–33837. 10.52202/075280-1467

Perrett, D. I., Xiao, D., Barraclough, N. E., Keysers, C., & Oram, M. W. (2009). Seeing the future: Natural image sequences produce “anticipatory” neuronal activity and bias perceptual report. Quarterly Journal of Experimental Psychology, 62 (11), 2081–2104. 10.1080/17470210902959279

Piasini, E., Soltuzu, L., Muratore, P., Caramellino, R., Vinken, K., Op De Beeck, H., Balasubramanian, V., & Zoccolan, D. (2021). Temporal stability of stimulus representation increases along rodent visual cortical hierarchies. Nature Communications, 12 (1), 4448. 10.1038/s41467-021-24456-3

Raman, R., Bognár, A., Nejad, G. G., Taubert, N., Giese, M., & Vogels, R. (2023). Bodies in motion: Unraveling the distinct roles of motion and shape in dynamic body responses in the temporal cortex. Cell Reports, 42 (12), 113438. 10.1016/j.celrep.2023.113438

Ramezanpour, H., Ilic, F., Wildes, R. P., & Kar, K. (2024, February 28). Object motion representation in the macaque ventral stream – a gateway to understanding the brain’s intuitive physics engine. 10.1101/2024.02.23.581841

Raugel, J., d’Ascoli, S., Rapin, J., Wyart, V., & King, J.-R. (2025). Scaling and context steer LLMs along the same computational path as the human brain. 10.48550/ARXIV.2512.01591

Riesenhuber, M., & Poggio, T. (1999). Hierarchical models of object recognition in cortex. Nat Neurosci, 2 (11), 1019–1025. 10.1038/14819

Russ, B. E., Koyano, K. W., Day-Cooney, J., Perwez, N., & Leopold, D. A. (2023). Temporal continuity shapes visual responses of macaque face patch neurons. Neuron, 111 (6), 903–914.e3. 10.1016/j.neuron.2022.12.021

Sartzetaki, C., Zonneveld, A. W., Oyarzo, P., Gifford, A. T., Cichy, R. M., Mettes, P., & Groen, I. I. (2025, October 28). The human brain as a dynamic mixture of expert models in video understanding. 10.1101/2025.10.27.684803

Schmolesky, M. T., Wang, Y., Hanes, D. P., Thompson, K. G., Leutgeb, S., Schall, J. D., & Leventhal, A. G. (1998). Signal timing across the macaque visual system. Journal of Neurophysiology, 79 (6), 3272–3278. 10.1152/jn.1998.79.6.3272

Schönmann, I., Szewczyk, J., De Lange, F. P., & Heilbron, M. (2025, April). Stimulus dependencies—rather than next-word prediction—can explain pre-onset brain encoding during natural listening. 10.7554/eLife.106543.1

Shepard, R. N., & Chipman, S. (1970). Second-order isomorphism of internal representations: Shapes of states. Cognitive Psychology, 1 (1), 1–17. 10.1016/0010-0285(70)90002-2

Siméoni, O., Vo, H. V., Seitzer, M., Baldassarre, F., Oquab, M., Jose, C., Khalidov, V., Szafraniec, M., Yi, S., Ramamonjisoa, M., Massa, F., Haziza, D., Wehrstedt, L., Wang, J., Darcet, T., Moutakanni, T., Sentana, L., Roberts, C., Vedaldi, A., … Bojanowski, P. (2025). DINOv3. 10.48550/ARXIV.2508.10104

Supèr, H., & Roelfsema, P. R. (2005). Chronic multiunit recordings in behaving animals: Advantages and limitations. In Development, Dynamics and Pathiology of Neuronal Networks: From Molecules to Functional Circuits (pp. 263–282, Vol. 147). Elsevier. 10.1016/S0079-6123(04)47020-4

Tschannen, M., Gritsenko, A., Wang, X., Naeem, M. F., Alabdulmohsin, I., Parthasarathy, N., Evans, T., Beyer, L., Xia, Y., Mustafa, B., Hénaff, O., Harmsen, J., Steiner, A., & Zhai, X. (2025). SigLIP 2: Multilingual Vision-Language Encoders with Improved Semantic Understanding, Localization, and Dense Features. 10.48550/ARXIV.2502.14786

Wilson, J. M., Jedoui, K., Papale, P., Livingstone, M., Gardner, J. L., & Yamins, D. L. K. (2026, May 21). A hierarchical computational motif unifies neural dynamics across the ventral visual stream. 10.64898/2026.05.18.726101

Wiskott, L., & Sejnowski, T. J. (2002). Slow feature analysis: Unsupervised learning of invariances. Neural Computation, 14 (4), 715–770. 10.1162/089976602317318938

Woo, S., Debnath, S., Hu, R., Chen, X., Liu, Z., Kweon, I. S., & Xie, S. (2023). ConvNeXt V2: Co-designing and Scaling ConvNets with Masked Autoencoders. 10.48550/ARXIV.2301.00808

Xiao, W., Causin, T., Vinken, K., & Livingstone, M. (2026). Response Dynamics in Macaque Ventral Stream Recapitulate the Visual Hierarchy. eneuro, 13 (11), ENEURO.0159–26.2026. 10.1523/ENEURO.0159-26.2026

Yamins, D. L. K., Hong, H., Cadieu, C. F., Solomon, E. A., Seibert, D., & DiCarlo, J. J. (2014). Performance-optimized hierarchical models predict neural responses in higher visual cortex. Proc. Natl. Acad. Sci. U.S.A., 111 (23), 8619–8624. 10.1073/pnas.1403112111

Zeiler, M. D., & Fergus, R. (2013). Visualizing and understanding convolutional networks. 10.48550/ARXIV.1311.2901

Zhang, Y., Li, M., Long, D., Zhang, X., Lin, H., Yang, B., Xie, P., Yang, A., Liu, D., Lin, J., Huang, F., & Zhou, J. (2025). Qwen3 Embedding: Advancing Text Embedding and Reranking Through Foundation Models. 10.48550/ARXIV.2506.05176

Zonneveld, A. W., Eijk, L. v. d., Mettes, P., & Groen, I. (2026). Beyond snapshot vision: Decoding dynamic videos from temporally evolving neural activity. 9th Annual Conference on Cognitive Computational Neuroscience. https://openreview.net/forum?id=njGrPMAocE

